# Serotonergic Cells in Stem Cell-Derived Islets Are Transcriptionally Distinct from Intestinal Enterochromaffin Cells

**DOI:** 10.64898/2026.12.21.775928

**Authors:** Kameron Bradley, Matthew Ishahak, Enrique Eduardo Sanchez-Castro, Jeffrey R. Millman

## Abstract

Stem cell-derived islets (SC-islets) offer a promising source of insulin-producing β cells for treating type 1 diabetes. However, this in vitro differentiation also generates an unintended population of stem cell-derived serotonergic islet cells (SC-SICs). Although these cells share canonical markers with intestinal enterochromaffin (EC) cells, their transcriptional identity and relationship to intestinal EC cells remain unclear. Here, we integrated single-cell and single-nucleus sequencing data from 15 human studies to characterize the transcriptional identity of SC-SICs. Across six SC-islet studies, 68-98% of SC-SICs met an expression threshold based on four canonical EC cell markers (*TPH1*, *SLC18A1*, *FEV*, and *LMX1A*) and calibrated using primary intestinal enteroendocrine cells. Despite this similarity, relative to primary intestinal EC cells, SC-SICs exhibited reduced expression of a 28-gene intestinal EC cell-enriched program and increased expression of a distinct 84-gene program enriched for synaptic pathways. These transcriptional differences were conserved across multiple stem cell lines and differentiation protocols and extended to comparisons with EC cells derived from human pluripotent stem cells through intestinal organoid differentiation. These distinctions persisted following transplantation or extended culture, even as canonical EC cell marker expression declined in most comparisons. Regulatory network analysis identified 23 candidate transcription factors with shared regulatory features across SC-SICs and intestinal EC cells. Together, these findings establish SC-SICs as a reproducible serotonergic endocrine state transcriptionally distinct from intestinal EC cells and challenge the interpretation of serotonergic cell formation as evidence of intestinal differentiation. Our findings provide a molecular framework for distinguishing changes in cell composition from changes in transcriptional identity during SC-islet differentiation and manufacturing.

## INTRODUCTION

Human pluripotent stem cell (hPSC)-derived islets (SC-islets) have entered clinical testing as a cell replacement therapy for type 1 diabetes (Reichman et al., 2025). Although SC-islet differentiation protocols aim to reproduce the endocrine cell populations of primary human islets, they also generate an endocrine population that expresses serotonin-associated genes (Augsornworawat et al., 2023; Balboa et al., 2022; Veres et al., 2019; Weng et al., 2020; Wu et al., 2026; Zhu et al., 2023). These cells contain serotonin, and SC-islets release it in response to KCl-induced depolarization but not high glucose (Veres et al., 2019). In one protocol, serotonin content became substantial only at the last stage of differentiation (Augsornworawat et al., 2023). These cells accounted for 8-25% of SC-islet yield across five differentiation protocols (Wu et al., 2026) and, in one differentiation, outnumbered β-like cells almost two to one (Weng et al., 2020). The proportion of serotonergic cells generated during SC-islet differentiation can vary with changes in cytoskeletal organization or developmental signaling (Hogrebe et al., 2026; Misra et al., 2026). What these cells do in SC-islets or grafts remains unknown (Augsornworawat et al., 2020; Misra et al., 2026), and establishing their identity is an important step toward answering this question. These cells have often been called enterochromaffin (EC) cells because of their resemblance to intestinal EC cells (Augsornworawat et al., 2020; Balboa et al., 2022; Veres et al., 2019; Zhu et al., 2023). EC cells are the largest enteroendocrine cell (EEC) population in the human intestine (Sjölund et al., 1983) and the main source of serotonin outside the brain (Côté et al., 2003; Mawe and Hoffman, 2013).

Previous studies have reported expression of EC-associated genes alongside features of pancreatic endocrine gene regulation in the serotonergic cells of SC-islets (Augsornworawat et al., 2023; Jing et al., 2026; Misra et al., 2026; Schmidt et al., 2024). Serotonin production, however, is not unique to EC cells. β cells and serotonin-producing neurons share developmental programs (Ohta et al., 2011). Guinea pig β cells contain serotonin (Jaim-Etcheverry and Zieher, 1968), mouse islet cells synthesize it from an exogenous precursor (Ekholm et al., 1971), and human β cells synthesize and release it (Almaça et al., 2016). We therefore use the term stem cell-derived serotonergic islet cells (SC-SICs) (Sanchez-Castro et al., 2026) to describe their serotonergic phenotype without assuming an intestinal EC cell identity. Human intestinal atlases provide reference profiles for primary intestinal EC cells (Elmentaite et al., 2021; Hickey et al., 2023), and hPSC-derived intestinal organoids provide serotonin-expressing EECs (McCauley et al., 2023; Sinagoga et al., 2018). Transcriptional differences between SC-SICs and primary intestinal EC cells may partly reflect developmental immaturity or culture conditions associated with SC-islet differentiation. Comparing SC-SICs with EC cells from intestinal organoid grafts allows us to ask whether the same differences are evident when both populations are derived from hPSCs. Previous comparisons have relied on a small set of human EC cell genes (Misra et al., 2026) or on mouse intestinal EECs (Jing et al., 2026). It remains unclear how closely SC-SICs generated with different protocols resemble primary intestinal EC cells across the transcriptome and whether this resemblance changes after transplantation or extended culture in vitro.

Here, we perform an integrative analysis of single-cell and single-nucleus sequencing data from 15 human studies to determine which expression differences are conserved across laboratories, cell lines and differentiation protocols. We compare SC-SICs with primary intestinal EC cells, EC cells from hPSC-derived human intestinal organoid (HIO) grafts, other SC endocrine cells and primary human islet cells. SC-SICs share four core markers with intestinal EC cells. In each of the six SC-islet studies, most SC-SICs meet the four-marker score cutoff derived from intestinal EECs. Compared with intestinal EC cells, SC-SICs have lower expression of a subset of intestinal EC cell genes and express a distinct transcriptional program enriched for synaptic genes. These differences persist at every endpoint examined after transplantation or extended culture. We also identify candidate transcription factors that may regulate gene expression in both SC-SICs and intestinal EC cells. Our findings indicate that the four shared markers alone are insufficient to establish intestinal EC cell identity in SC-islet preparations intended for cell replacement therapy.

## RESULTS

### SC-SICs share four core EC cell markers with intestinal EC cells

We compared stem cell-derived serotonergic islet cells (SC-SICs) with intestinal enterochromaffin (EC) cells to determine how closely the two populations resembled one another. We aggregated 139,673 endocrine cells with published cell-type labels from 15 single-cell and single-nucleus RNA sequencing studies of primary intestine, human intestinal organoid (HIO) grafts, stem cell-derived islets (SC-islets) and primary adult islets (Figure 1A-C). We retained the published labels so that each population was defined by the original study. All six SC-islet studies annotated an SC-SIC population, which accounted for 10.4-46.2% of labeled endocrine cells in vitro across studies (Figure 1C; Table S1).

**Figure 1.**
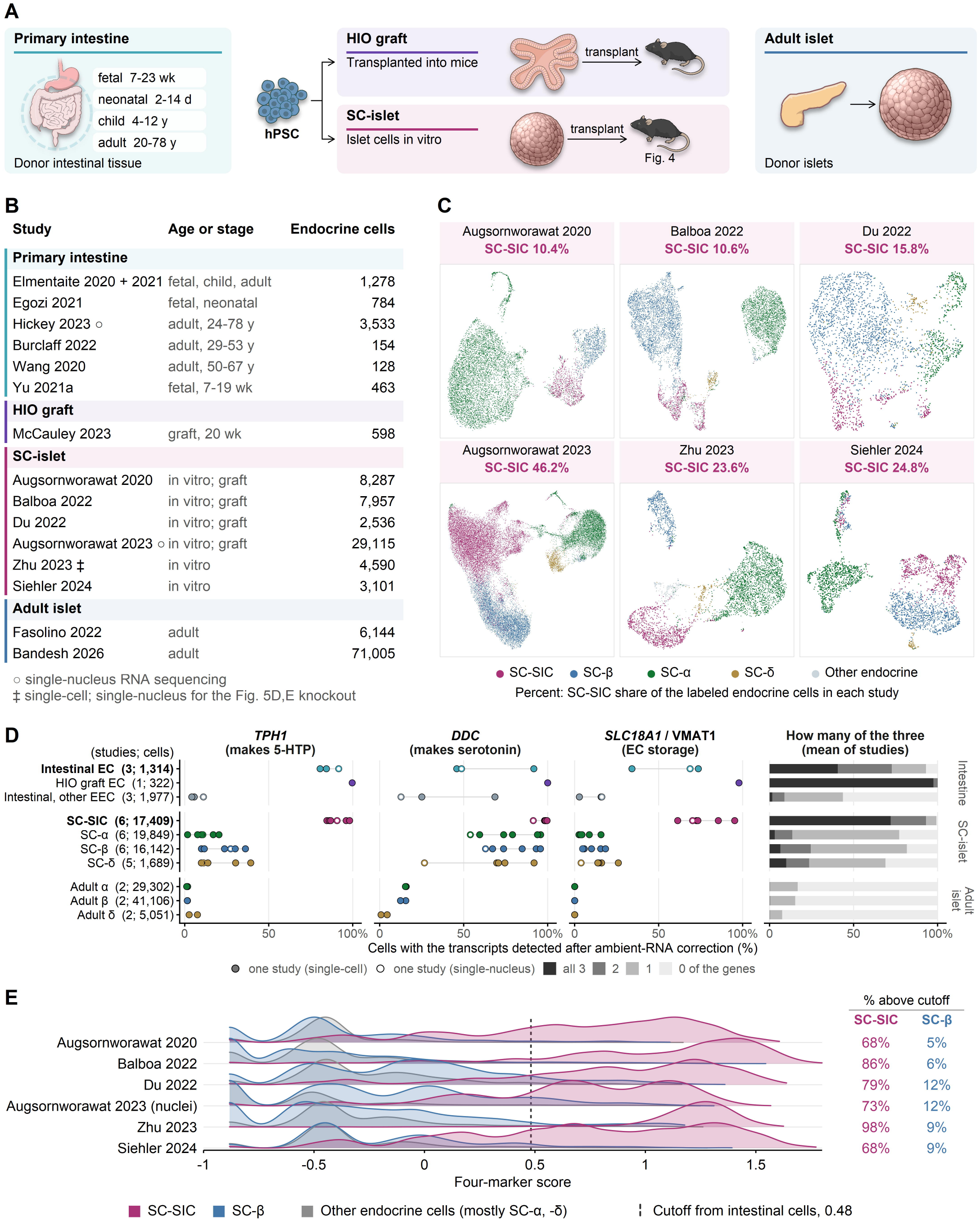
Endocrine cell populations and serotonergic characteristics of SC-SICs. **(A)** Sources of the intestinal and islet endocrine cells analyzed. Human pluripotent stem cells (hPSCs) were differentiated into human intestinal organoids (HIOs) or stem cell-derived islets (SC-islets). Illustrations courtesy of NIAID BioArt. **(B)** Counts of endocrine cells with published cell-type labels in the 15 studies. All analyses, including the ages in A and counts in B, exclude seven pediatric donors with Crohn’s disease from Elmentaite 2020. **(C)** Uniform manifold approximation and projection (UMAP) of endocrine cells in each SC-islet study. Colors indicate published labels. Percentages give the proportion of stem cell-derived serotonergic islet cells (SC-SICs) among all labeled endocrine cells in each study. “Other endocrine” includes all remaining endocrine labels. **(D)** Detection of *TPH1*, *DDC* and *SLC18A1* at a SoupX-corrected count ≥ 0.5 per transcript. Each point represents one study and gives the percentage of cells or nuclei in that population with detectable transcript. Filled circles denote whole cells and open circles denote nuclei. Grey lines span the range across studies. Stacked bars show the mean percentages with all three, two, one or none of the transcripts detected, weighting studies equally. Row labels give study and cell counts. Populations with fewer than 30 cells or nuclei in a study were omitted. Intestinal enterochromaffin (EC) cells and other enteroendocrine cells (EECs) come from three studies with distinct EC cell labels (Elmentaite 2020 + 2021, Egozi 2021 and Hickey 2023). HIO graft EC cells correspond to Endocrine_1 in McCauley 2023. **(E)** Four-marker scores based on *TPH1*, *SLC18A1*, *FEV* and *LMX1A* in each SC-islet study. Grey curves include SC-α, SC-δ, SC-ε and SC-γ cells. Polyhormonal and progenitor cells in “Other endocrine” in C were excluded. Each curve is scaled to its own peak. Percentages give the fractions of SC-SICs and SC-β cells at or above the score cutoff (dashed line, 0.48). Full classification also required detection of at least two markers and neighborhood support (Figure S1E). SC-islet data in B-E are restricted to in vitro samples. Figure 4 includes grafts from the four studies marked “graft” in B. “Nuclei” denotes single-nucleus RNA sequencing. 5-HTP, 5-hydroxytryptophan. VMAT1, vesicular monoamine transporter 1. See also Figure S1 and Tables S1-S3.

All six SC-islet studies reported *TPH1* expression or included *TPH1* among the markers examined (Augsornworawat et al., 2020, 2023; Balboa et al., 2022; Du et al., 2022; Siehler et al., 2024; Zhu et al., 2023). *TPH1* and *DDC* encode enzymes involved in serotonin synthesis, and *SLC18A1* encodes the transporter that loads serotonin into vesicles (Veres et al., 2019). After correction for ambient RNA, we detected all three transcripts together in an average of 72.0% of SC-SICs across six studies and 40.6% of primary intestinal EC cells across three studies (Figure 1D, Table S2). The corresponding averages were 3.0% of SC-α, 6.5% of SC-β and 9.9% of SC-δ cells across studies with at least 30 cells of the respective type. All three genes were co-detected in only one of 75,459 adult islet α, β and δ cells. Some studies used *TPH1* or *SLC18A1* to identify SC-SICs, so the higher frequency of co-detection in SC-SICs may partly reflect how the cells were labeled.

Like intestinal EC cells, SC-SICs expressed *TPH1* and *SLC18A1* and the transcription factors *FEV* and *LMX1A* (Elmentaite et al., 2021; Gross et al., 2016). We used these four genes to score individual cells and fitted a cutoff using broad EEC labels from four primary intestinal studies (Table S3). In the six SC-islet studies, 68-98% of SC-SICs met the score cutoff (Figure 1E). The full classifier also required at least two detected markers and support from transcriptionally similar cells (Figure S1A-D, Supplemental Note 1). Three of the four fitting studies lacked EC-specific labels and contributed only to classifier development and evaluation. Subsequent comparisons of intestinal EC cells used published EC cell labels, including those from the Gut Cell Atlas for the fourth fitting study, Elmentaite 2020. Among cells labeled as EC cells in the held-out datasets, 14-71% met all three criteria in primary intestine and 99% in HIO grafts (Figure S1B). Across the six studies, the full classifier identified 66-98% of SC-SICs and 1-8% of other SC endocrine cells as EC cells (Figure S1E). The classifier therefore distinguished most SC-SICs from other SC endocrine cells but grouped them with intestinal EC cells.

### SC-SICs have reduced intestinal gene expression and a distinct transcriptional program

We next examined whether the resemblance between SC-SICs and intestinal EC cells extended beyond the four markers. We compared the expression profile of each population with that of the other endocrine cells in the same tissue. In every SC-islet study, expression differences between SC-SICs and other SC endocrine cells partly agreed with those between intestinal EC cells and other EECs (Figure 2A). Median Spearman correlations of fold changes across expressed genes were 0.145-0.196 for SC-SICs, −0.025 to 0.043 for SC-β cells and 0.228-0.240 between intestinal studies. HIO graft EC cells (McCauley et al., 2023) correlated more strongly with intestinal EC cell signatures than SC-SICs did (median 0.360). When we compared whole expression profiles, every SC-SIC sample correlated more strongly with adult islet β cells (r = 0.42-0.52) than with primary intestinal EC cells (r = 0.06-0.20, Figure 2B). Correlations with serotonergic neurons from an adult human brain atlas (Siletti et al., 2023) were similar for SC-SICs, SC-β and SC-α cells. Expression was lower in SC-SICs than in SC-β cells for *TPH2* in nine of ten samples and for *SLC6A4* in all ten (Table S4).

**Figure 2.**
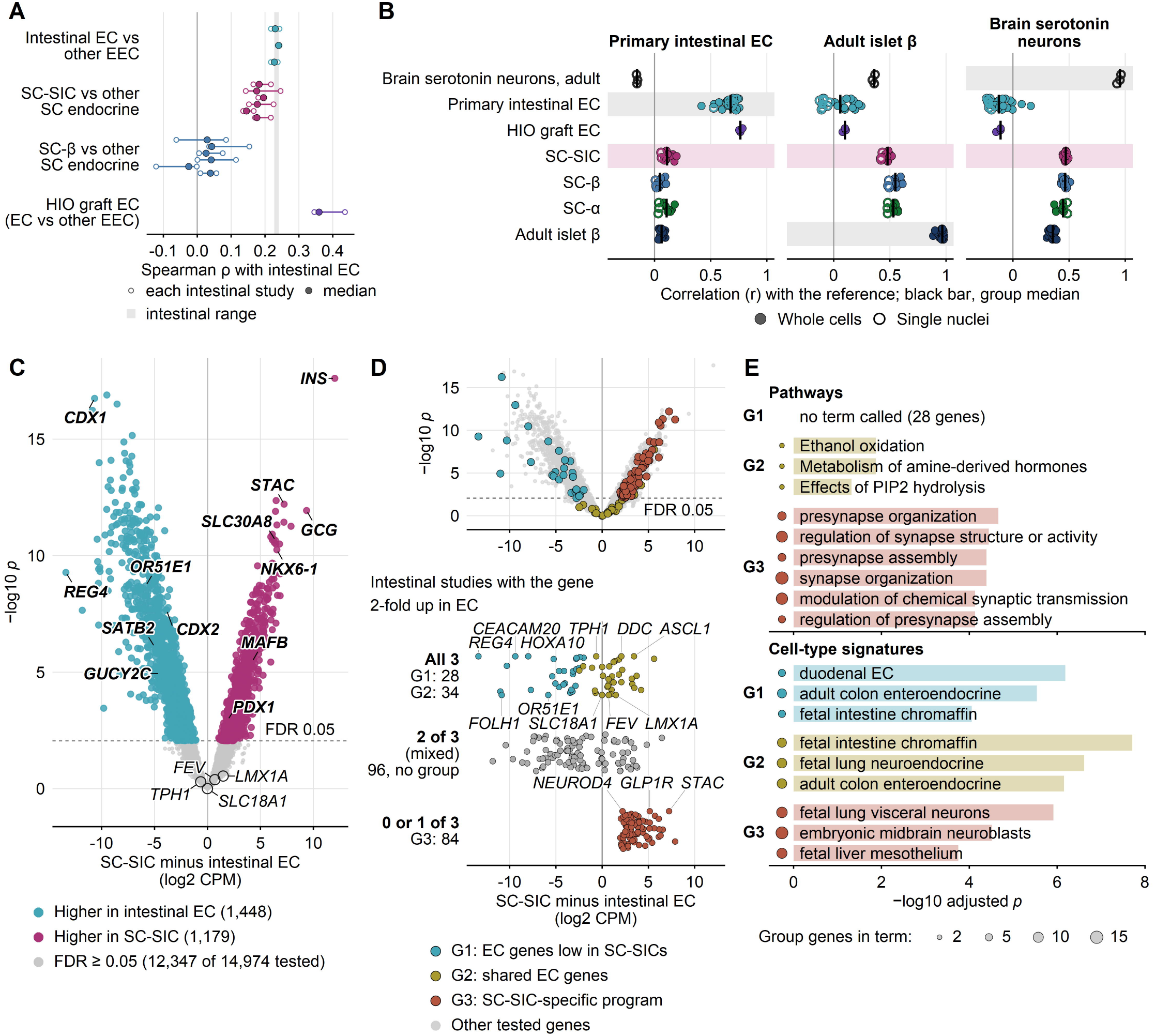
Transcriptomic comparisons of SC-SICs and definition of the three gene groups. **(A)** Spearman correlations between within-study differential expression signatures and intestinal EC cell signatures. Each signature consists of gene-level log2 fold changes relative to other endocrine cells. The SC-β comparison excludes SC-SICs from the reference population. The HIO comparison uses Endocrine_1 versus Endocrine_2 across three grafts (McCauley 2023). Open circles show correlations with individual intestinal EC cell versus other EEC signatures. Filled circles show the median across three intestinal studies (the other two for each intestinal study). Shading spans the three intestinal medians. **(B)** Each column shows Pearson correlations between individual pseudobulk profiles and the mean profile of primary intestinal EC cells, adult islet β cells or adult brain serotonergic neurons. We calculated correlations across 2,000 variable genes. Each reference mean excludes the profile being evaluated. Each point represents a sample or donor. Filled circles denote whole cells and open circles denote nuclei. Black bars mark medians. Profiles required at least 10 cells or nuclei per population, a threshold met by 22 of the 33 intestinal donors in C. The three adult brain donors each contributed at least 30 serotonergic nuclei (Siletti et al., 2023). Pooling the two Zhu 2023 time points yielded ten SC-islet samples. **(C)** Differential expression across 14,974 genes in 11 in vitro SC-islet samples (Zhu 2023 time points counted separately) and 33 intestinal donors. The horizontal axis shows log2 fold change (SC-SICs minus intestinal EC cells) and the vertical axis shows −log10 of the unadjusted p value. We used limma-voom with study as a correlated block and Benjamini-Hochberg correction. The dashed line marks the largest unadjusted p value with a false discovery rate (FDR) < 0.05. No fold-change cutoff was applied. Teal and magenta indicate higher expression in intestinal EC cells and SC-SICs, respectively. Grey indicates FDR ≥ 0.05. Open rings mark the four EC cell markers. **(D)** Genes from C colored by group (top) and arranged by the number of intestinal studies with at least twofold EC cell enrichment relative to other EECs (bottom). G1 (teal, 28 EC cell genes low in SC-SICs) and G2 (gold, 34 shared EC cell genes) met this enrichment criterion in all three studies. G3 (red, 84 genes in the SC-SIC-specific program) met it in at most one. The 96 mixed genes met it in two studies and would otherwise qualify for G1 or G2. They remain unassigned. Horizontal positions match C. Vertical positions within rows are arbitrary. **(E)** Pathway (Gene Ontology Biological Process, Reactome and Hallmark) and cell-type signature (Molecular Signatures Database [MSigDB] C8) enrichment relative to all genes tested in C. We used one-sided hypergeometric tests with Benjamini-Hochberg correction within each gene group and collection. The top terms with adjusted p < 0.05 are shown, with one cell-type signature per source study and tissue. Bar length indicates −log10 of the adjusted p value, color indicates gene group and dot area indicates the number of group genes in the term. SC-islet data come from in vitro samples only. See also Figures S2 and S3 and Tables S3-S6.

To identify the genes underlying the partial transcriptional similarity to intestinal EC cells, we compared gene expression in 11 SC-SIC samples from six studies with 33 intestinal tissue donor samples from the three studies with published EC cell labels. Of the 14,974 genes tested, 1,448 had higher expression in intestinal EC cells and 1,179 had higher expression in SC-SICs at a false discovery rate (FDR) < 0.05. All 2,627 differed by more than twofold (Figure 2C, Table S5). None of the four classifier markers differed significantly. Culture conditions may contribute to these differences, as all SC-SIC samples were cultured in vitro and all intestinal EC cell samples came from primary tissue.

To reduce the influence of culture conditions and tissue source, we assessed gene enrichment within each tissue, comparing SC-SICs with other SC endocrine cells and intestinal EC cells with other EECs. We then selected three groups of genes based on this enrichment and differential expression between SC-SICs and intestinal EC cells (Figure 2D, Table S3). The EC cell genes low in SC-SICs (G1, 28 genes) were EC-enriched (at least twofold higher than in other EECs) in all three intestinal studies and had significantly lower expression in SC-SICs.

The other two groups were derived from 318 genes expressed at least twofold higher in SC-SICs than in other SC endocrine cells in at least five of the six SC-islet studies. The shared EC cell genes (G2, 34 genes) were EC-enriched in all three intestinal studies and not significantly lower in SC-SICs, whereas the SC-SIC-specific program (G3, 84 genes) met the intestinal EC cell enrichment criterion in at most one study and had significantly higher expression in SC-SICs. These groups represent selected subsets of genes. Shared enrichment in G2 does not imply equivalent expression in SC-SICs and intestinal EC cells. The expression profiles of all 34 G2 genes and all 84 G3 genes are shown in Figure S2A and Figure S2B, respectively.

G1 included the intestinal epithelial genes *REG4* and *CEACAM20*, G2 included all four EC cell markers as well as *ASCL1* and *RYR2*, and G3 included *STAC* and *ANKS1B*. Both EC cell gene groups were enriched for intestinal EC cell and EEC signatures, whereas the SC-SIC-specific program was enriched for synaptic pathways (Figure 2E). G3 remained enriched for synapse organization when we broadened the groups to include genes enriched in intestinal EC cells in two of the three studies (Figure S3A,B). We separately assessed how sensitive the differential expression results were to the number of independent studies. When the same test statistics were evaluated on seven degrees of freedom, approximating studies as replicates, 1,060 of the 2,627 genes remained significant, including 20 of 28 G1 and 36 of 84 G3 genes (Table S5).

We next compared expression of all three groups across studies and cell types. G3 expression was higher in other SC endocrine cells than in adult islet cells (Figure 3A). We asked how consistently G1 and G3 distinguished SC-SICs from intestinal EC cells across studies. For 20 of the 28 G1 genes, expression was lower in every SC-islet study than in every primary intestinal study (Figure 3B, Table S6). HIO graft EC cells are also derived from stem cells but develop in an intestinal tissue model. Their median expression of these genes was at least as high as in primary intestinal EC cells and substantially higher than in every SC-SIC sample. In a separate comparison, 1,567 protein-coding genes differed at least twofold between SC-SICs and both intestinal references and met the consistency criterion described in the Methods. We used fold changes alone because only three HIO graft EC cell samples were available. For 72% of these genes, other SC endocrine cells differed in the same direction (Table S6).

**Figure 3.**
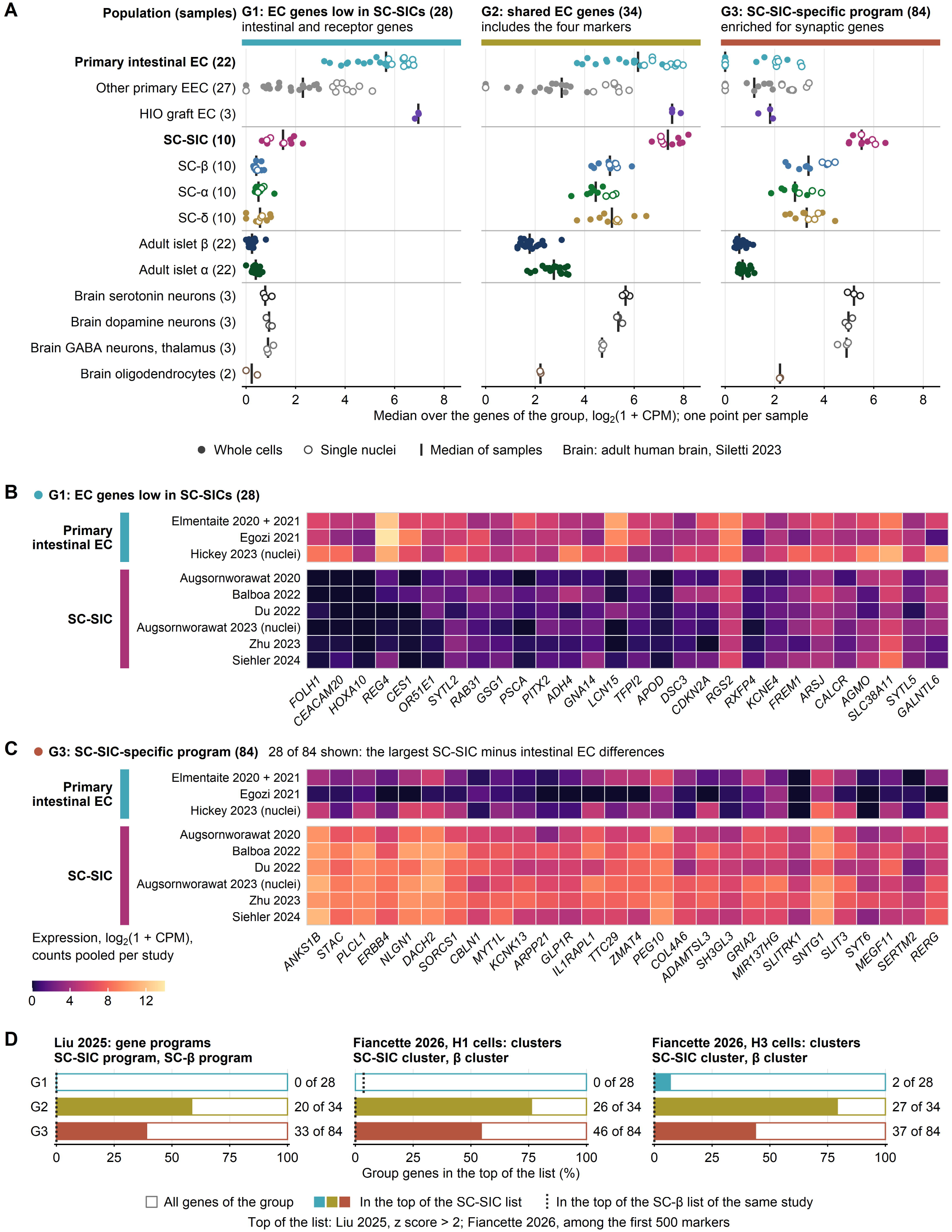
Expression and reproducibility of the three gene groups across studies and cell populations. **(A)** Median expression across genes in each group. Counts were pooled by sample or donor and cell population and transformed to log2(1 + CPM). Points represent samples or donors with at least 10 cells or nuclei of the population (at least 30 nuclei per brain donor). Filled circles denote whole cells and open circles denote nuclei. Black bars mark medians across profiles. Oligodendrocytes provide a non-neuronal comparison. Bold labels indicate the populations compared in Figure 2C. **(B)** Expression of the 28 G1 genes in each study. Columns are ordered by the magnitude of the moderated t statistic in Figure 2C, from largest to smallest. **(C)** Expression of the 28 G3 genes with the largest expression differences (SC-SIC minus intestinal EC) in Figure 2C, ordered from largest to smallest difference. All 84 G3 genes are shown in Figure S2B. In B and C, counts were pooled within each study and cell population and transformed to log2(1 + CPM). Both panels share the color scale shown below C. **(D)** Percentage of each gene group represented among the top-ranked genes in the three SC-SIC lists from two preprints (bars) and SC-β lists from the same study (dotted lines). Percentages use all 28 G1, 34 G2 or 84 G3 genes as the denominator. Labels give counts for the SC-SIC lists. Top-ranked genes had a z score > 2 in the corresponding gene program (Liu et al., 2025) or ranked among the first 500 markers of the corresponding cluster (Fiancette et al., 2026). SC-islet data come from in vitro samples only. CPM, counts per million. See also Figures S2 and S4 and Tables S3 and S6-S8.

Of the 28 SC-SIC-specific program genes with the largest expression differences from intestinal EC cells, 23 (including the synaptic genes *NLGN1*, *CBLN1* and *SYT6*) had higher expression in every SC-islet study than in every primary intestinal study (Figure 3C, Table S6). Three SC-SIC gene lists from two preprints (Fiancette et al., 2026; Liu et al., 2025) included 33-46 of the 84 SC-SIC-specific program genes and 20-27 of the 34 shared EC cell genes among their top-ranked genes, but at most two of the 28 EC cell genes low in SC-SICs (Figure 3D, Table S7).

We examined two human fetal pancreas datasets (Olaniru et al., 2023; Yu et al., 2021b) to determine whether the cells with the highest expression of serotonin pathway genes also expressed G3 at high levels. In both datasets, endocrine progenitors had the highest scores for *TPH1*, *DDC* and *SLC18A1* relative to matched random gene sets. In both datasets, mean G3 scores in endocrine progenitors fell within the central 95% of matched random-set scores for the 74 genes assessed. Among endocrine cells, the mean G3 score was above this range in δ cells in the Olaniru dataset and below it in α and β cells in the Yu dataset (Figure S4A, Table S8).

In the adult brain, all nine neuronal populations examined, including dopaminergic and GABAergic neurons, had higher median G3 expression than any of the four non-neuronal populations (Figure S4B, Table S8). G3 therefore distinguished SC-SICs from intestinal EC cells and other SC endocrine cells, but its expression extended beyond serotonergic cells.

### SC-SICs remain transcriptionally distinct from intestinal EC cells after transplantation and extended culture

We asked whether SC-SICs became more similar to intestinal EC cells after transplantation or extended culture. SC-SIC proportions rose in some grafts and fell in others. SC-SICs still accounted for 29-48% of mature endocrine cells in 6-month HUES8 grafts from two studies (Figure 4A, Figure S5). In all four in vitro time courses (Augsornworawat et al., 2023; Balboa et al., 2022; Veres et al., 2019; Zhu et al., 2023), the SC-SIC proportion was lower at the final time point than at its peak (one to three samples per time point). Within the SC-SIC population, the proportion of cells at or above the four-marker score cutoff increased in two of eight transplantation comparisons, changed little in one and decreased in five (Figure S6A, Table S9). This proportion decreased at all three extended-culture endpoints, two of which were represented by single samples. Across all eight transplantation comparisons, the median change in expression across 26 cholesterol-synthesis genes was negative in SC-SICs, SC-β and SC-α cells (Figure S6B).

**Figure 4.**
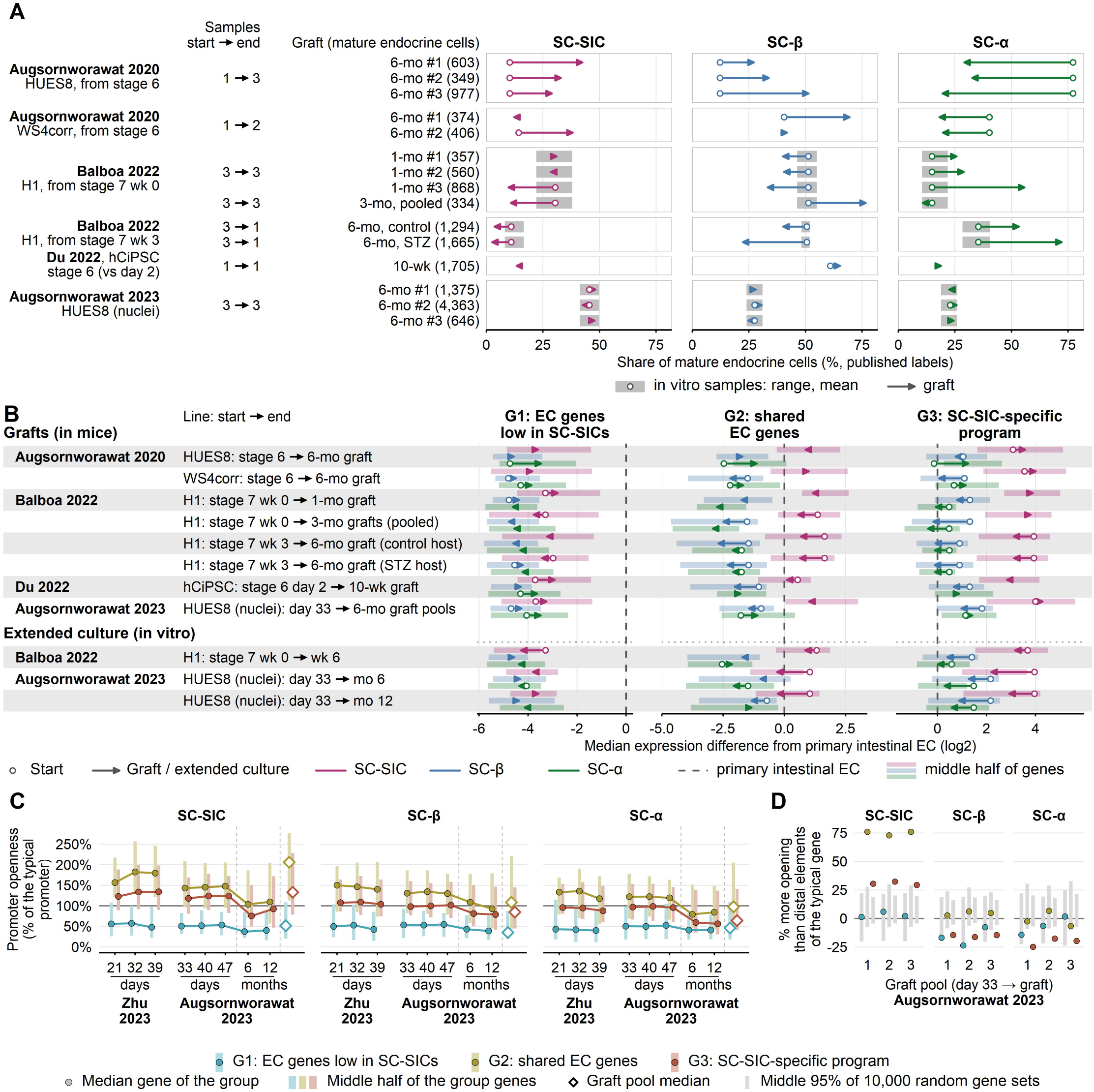
Endocrine composition, gene-group expression and chromatin accessibility of SC-islets over time in culture and after transplantation. **(A)** Proportions of SC-SICs, SC-β cells and SC-α cells among mature endocrine cells, including SC-δ cells and cells with other hormone labels in the denominator. Open circles mark the mean of the in vitro sample percentages for the same cell line before transplantation. Grey bars span the sample range. Arrows run from the mean to each graft value (arrowhead). Numbers in parentheses give mature endocrine cell counts. The WS4corr baseline is from Maxwell 2020. **(B)** Expression of each gene group (Figure 2D) relative to primary intestinal EC cells. The reference (zero) is the mean of the pooled EC cell profiles from three equally weighted intestinal studies. For each sample, we took the median difference in log2(1 + CPM) across genes in the group. Arrows connect the mean of these sample medians at baseline to the mean after transplantation or extended culture. Pale bars show the interquartile range across genes at each endpoint after averaging the difference for each gene across samples. In A and B, rows from the same study and starting time point share baseline samples. Arrowheads alone indicate changes too small to display an arrow. The three Balboa 2022 graft samples at 3 months were pooled into one endpoint. The three Augsornworawat 2023 graft pools were analyzed separately, each with three grafts from three mice. **(C)** Median promoter accessibility for each gene group relative to the median across genes with promoter peaks in the same cell type and sample (100%). Lines connect culture samples within each study. Zhu 2023 followed one differentiation on days 21, 32 and 39. Augsornworawat 2023 sampled stage 6 weeks 2-4 (days 33, 40 and 47) and months 6 and 12. Stage 1 begins on day 0 in both studies and stage 6 on day 19 in Augsornworawat 2023. Pale bars span the interquartile range across genes in each group. Diamonds summarize the same three graft pools as in D. Each diamond marks the median of the three group medians. Its bar spans the interquartile range of gene values after taking the median for each gene across pools. Peak sets and promoter annotations differ between studies. **(D)** Change in distal accessibility from the mean of three in vitro samples to each 6-month graft pool in Augsornworawat 2023. For each pool, d is the median change across genes in the group minus the median change across all measured genes in that cell type, both on the log2(1 + CPM) scale. Points show 100 × (2^ d − 1). Grey bars span the 2.5th to 97.5th percentiles of changes in 10,000 random gene sets matched for size and baseline accessibility within each cell type. Two-sided empirical p values were unadjusted and are not plotted. CPM, counts per million. “Nuclei” denotes single-nucleus RNA sequencing. hCiPSC, human chemically induced pluripotent stem cell. STZ, streptozotocin. wk, week. mo, month. See also Figures S5 and S6 and Tables S9, S12 and S13.

Relative to primary intestinal EC cells, G1 expression remained lower and G3 expression higher in SC-SICs in all eight transplantation comparisons across four studies and at all three extended-culture endpoints (Figure 4B, Table S9). In grafts, median log2 expression differences relative to intestinal EC cells remained negative for G1 (−3.83 to −2.79), positive for G3 (2.84-4.29) and near or above zero for G2. For G1, the difference narrowed relative to the in vitro baseline in five of eight graft comparisons and widened in three. Several comparisons shared an in vitro baseline. With few samples at individual endpoints, these comparisons describe the populations sampled at each time point and cannot establish the fate of individual cells.

We asked whether the expression differences between SC-SICs and intestinal EC cells were also apparent in chromatin accessibility. In chromatin accessibility data from two SC-islet studies, we assessed promoter accessibility relative to the median accessibility of all genes with a promoter peak in the same cell type and sample. Before extended culture, promoter accessibility for the SC-SIC-specific program was 118-134% of this reference in SC-SICs, compared with 88-109% in SC-β and SC-α cells (Figure 4C). In primary intestinal EC cells (Hickey et al., 2023), promoter accessibility for this program was only 34-43% of the reference, similar to that in other EECs (35-39%, Figure S6C). In the one study with chromatin measurements after both extended culture and transplantation (Augsornworawat et al., 2023), relative promoter accessibility for G2 and G3 in SC-SICs decreased toward or below the reference median after 6 and 12 months in culture but increased after transplantation. The increase exceeded the central 95% of matched random-set effects for G3 in all three graft pools, each from three mice, and for G2 in one pool. In SC-β and SC-α cells, promoter accessibility for both groups decreased below the matched range in all three pools (Figure S6D).

In the same three graft pools, the increase in distal accessibility in SC-SICs exceeded the median change across all genes by 73-76% near G2 genes and 29-32% near G3 genes (Figure 4D). Both increases exceeded the central 95% of matched random-set effects in all three pools. In the corresponding SC-SIC RNA profiles, G3 expression also increased after transplantation, whereas G2 expression changed little (Figure 4B, Table S9). Across studies, SC-SIC proportions and four-marker scores varied, but the differences in G1 and G3 expression from intestinal EC cells persisted at every endpoint examined.

### Transcription factor expression and regulon analysis nominate candidate regulators of the SC-SIC state

We next asked which transcription factors might regulate gene expression in both SC-SICs and intestinal EC cells. We chose SC-β cells as the comparator for SC-SICs because they are the intended product of differentiation. *LMX1A* and *FEV*, transcription factors expressed in intestinal EC cells, showed higher expression in SC-SICs than in SC-β cells in all six studies, with mean expression in SC-SICs within the range of primary intestinal EC cells (Figure 5A). *CDX2* expression was also higher in SC-SICs than in SC-β cells in all six studies, but mean expression in SC-SICs was lower than in every intestinal EC cell source.

**Figure 5.**
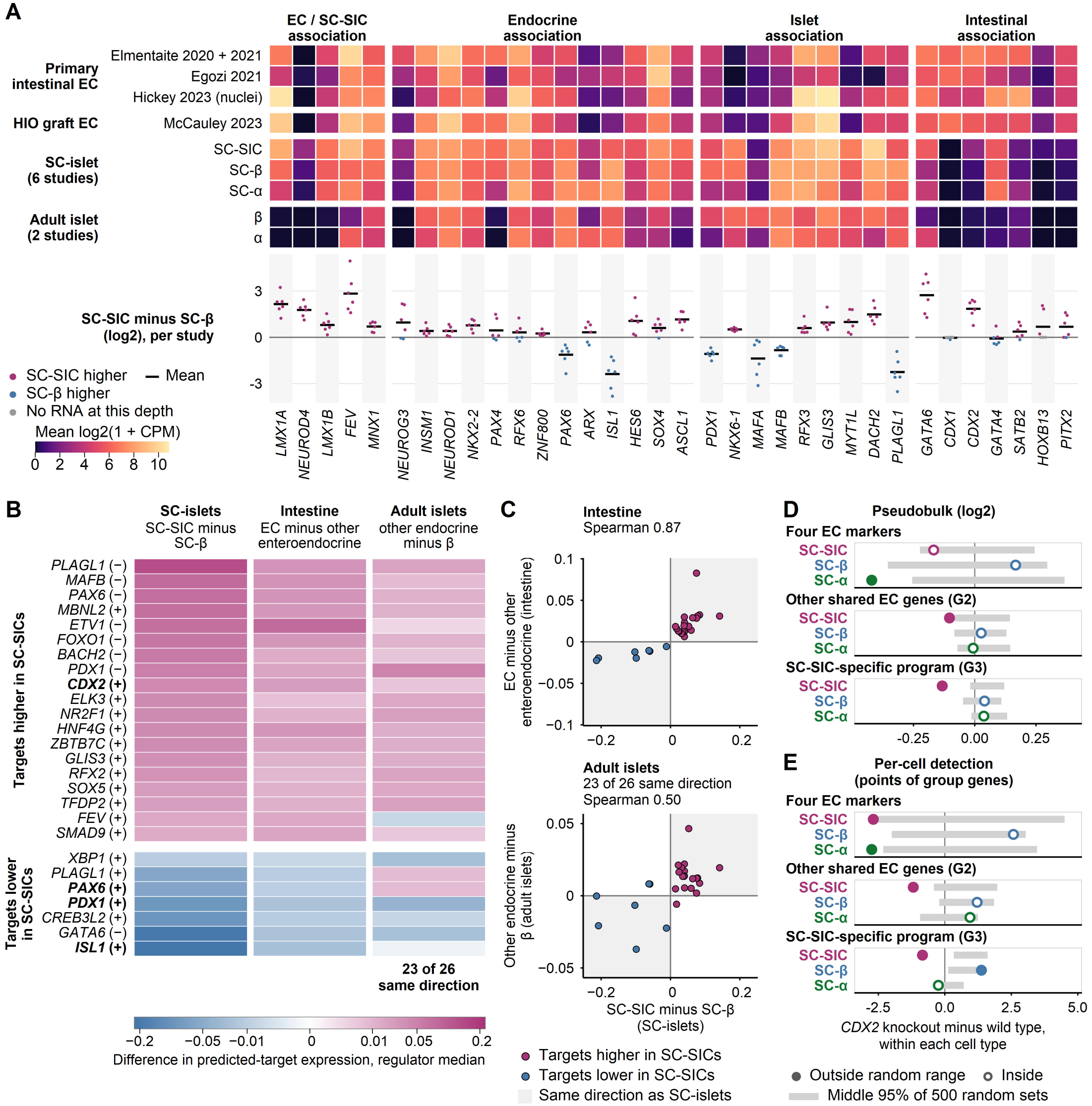
Candidate regulators of the SC-SIC state and transcriptional changes associated with *CDX2* knockout. **(A)** Mean pseudobulk expression of 34 transcription factors in log2(1 + CPM). Profiles above 569,504 molecules were downsampled to that depth. Studies contributed equally. The Elmentaite row averages the 2020 and 2021 datasets. HIO graft EC cells correspond to Endocrine_1 in McCauley 2023. Below the heatmap, points show SC-SIC minus SC-β expression in each study. Magenta indicates higher expression in SC-SICs, blue higher expression in SC-β cells and grey no detectable RNA in either population. Black bars mark means across studies. **(B)** Each row pairs a transcription factor with predicted targets whose expression correlated positively (+) or negatively (−) with that of the factor during network inference. Three of 23 factors appear with both target types, giving 26 rows. A regulon comprises the targets of one type for one factor in one network. Tiles show median differences in AUCell target scores across all corresponding regulons, including those that did not meet the reproducibility criteria (Figure S7A). From left to right, the comparisons are SC-SICs minus SC-β cells, intestinal EC cells minus other EECs and other adult islet endocrine cells minus adult β cells. Selection required agreement in direction between the first two comparisons. Colors follow a cube-root scale centered at zero. Bold labels mark the (+) entries for *CDX2*, *ISL1*, *PAX6* and *PDX1*, whose perturbations are discussed in the text. **(C)** Each point represents one row in B. The horizontal axis shows the SC-islet target score difference and the vertical axis the intestinal or adult-islet difference. Spearman correlations use all 26 entries. Magenta and blue indicate higher and lower scores in SC-SICs than in SC-β cells, respectively. Grey shading marks agreement in direction between comparisons. **(D)** Mean difference in pseudobulk log2(1 + CPM) expression across genes in each set between *CDX2* knockout and wild-type nuclei (knockout minus wild type) from day-21 SC-islets (Zhu 2023). We used transferred cell-type labels and downsampled the deeper genotype profile within each cell type across 20 draws. **(E)** Difference in the percentage of genes in each set detected per nucleus (knockout minus wild type, in percentage points) in the same nuclei as in D. We calculated differences within RNA-depth deciles and weighted them by the number of knockout nuclei per decile. In D and E, the gene sets comprise the four EC cell markers, the other 30 shared EC cell genes (G2) and the 84 G3 genes. Grey bars span the 2.5th to 97.5th percentiles of differences for 500 random gene sets matched for size and gene expression within each cell type. Filled points lie outside this range and open points within it. We compared one wild-type library with one *CDX2* knockout-clone library. The intervals show variation across matched gene sets. They cannot establish whether the differences would recur in independent experiments. CPM, counts per million. “Nuclei” denotes single-nucleus RNA sequencing. See also Figure S7 and Tables S10 and S11.

We then screened 1,113 regulons from 12 gene regulatory networks. A regulon is a set of predicted targets of one transcription factor in one network. We grouped targets into separate regulons according to whether their expression correlated positively (+) or negatively (−) with that of the factor in the network inference data. These correlations alone cannot establish activation or repression. The screen used target scores (AUCell), which measure how highly regulon targets rank by expression within each cell. To assess reproducibility, we excluded the study used to infer each regulon. Target score differences between SC-SICs and SC-β cells had to exceed matched random-set effects in the same direction in every remaining scored SC-islet study. Differences between intestinal EC cells and other EECs also had to agree in direction in every remaining eligible intestinal study.

Of 290 transcription factors, 23 had reproducible regulons of the same target type with a consistent direction in at least two networks and at least half of the networks containing that factor and target type (Figure 5B, Table S10). *PAX6*, *PDX1* and *PLAGL1* each qualified for both target types, yielding 26 entries. Target scores were higher in SC-SICs for 19 entries, including *CDX2* (+) and *FEV* (+), and lower for seven. In a separate comparison in adult islets, target score differences between other endocrine cells and β cells agreed in direction with the SC-islet comparison for 23 of 26 entries (Figure 5C). Ten of the 26 adult-islet values, including all three exceptions, were within 0.01 of zero. Of the 122 regulons associated with the selected entries, 79 were reproducible. In HIO graft EC cells, 78 of these 79 showed differences in the same direction as in primary intestine (Figure S7A). For each of the 19 entries with higher scores in SC-SICs, we compared the representation of G2 and G3 among its predicted targets. None showed a significant preference for either group (lowest q = 0.18, Figure S7B).

We examined *CDX2* in more detail because its expression was higher in SC-SICs than in SC-β cells in all six studies and it was identified as a candidate regulator in the screen. We transferred cell-type labels to day 21 SC-islet nuclei from a *CDX2* knockout study (Zhu et al., 2023). Among the five populations in Figure S7C, SC-SICs accounted for 19.3% of wild-type nuclei and 9.3% of *CDX2* knockout nuclei. The corresponding SC-α proportions were 37.7% and 61.3%. Because cell-type composition differed between genotypes, we analyzed each cell type separately, comparing changes in pseudobulk expression and per-nucleus gene detection with those of 500 expression-matched random gene sets (Figure 5D,E, Table S11). In SC-SICs, the change in detection of the four EC cell markers fell below the central 95% of changes for matched random sets, whereas the change in expression fell within this range. For the other 30 G2 genes and for G3, both expression and detection fell below their respective ranges. In SC-β cells, only G3 detection increased above this interval. In SC-α cells, only the four EC cell markers decreased below it, in both measures.

Of the 79 reproducible regulons, 78 had at least five targets detected in at least 5% of SC-SIC nuclei and qualified for the knockout comparison. For 42 of the 54 regulons with higher target scores in SC-SICs than in SC-β cells, the change in target expression in knockout SC-SICs fell below the median change for matched random gene sets. None of the 24 regulons with lower scores showed this pattern (Figure S7D, Table S11). Only one of the two reproducible *CDX2* regulons showed this decrease. Because each genotype was sequenced in a single library without experimental replication, these changes cannot be attributed to the loss of *CDX2* with certainty. Whether any of the 23 candidates directly regulates the shared EC cell genes or the SC-SIC-specific program remains to be tested.

## DISCUSSION

We identified a reproducible serotonergic endocrine state across six SC-islet studies that was transcriptionally distinct from intestinal EC cells. Most SC-SICs met the four-marker score cutoff derived from intestinal EECs. A previous study compared 16 EC cell markers conserved across three human intestinal datasets with markers of serotonergic cells in human stem cell-derived islets and in the pancreas of mice with conditional *Isl1* deletion (Misra et al., 2026). By comparing expression across the transcriptome and asking which genes were enriched within each tissue, we could distinguish three groups of genes. SC-SICs expressed a subset of intestinal EC cell genes at lower levels (G1), shared other EC cell genes with intestinal EC cells (G2) and expressed a distinct transcriptional program (G3). All four markers belonged to G2, so a comparison restricted to these markers missed both the lower expression of G1 and the higher expression of G3 in SC-SICs. Distinguishing G3 from shared EC cell genes also helps reconcile reports of neuronal gene expression in SC-islets. Two studies described neuronal programs in SC-SICs (Fiancette et al., 2026; Liu et al., 2025), and their published gene lists included many G3 genes. A neural gene program described in SC-β cells was also active in SC-SICs (Schmidt et al., 2024), but none of its 65 genes overlapped G3 (Table S7). Thus, even within SC-islets, the term neuronal program has been applied to different sets of genes.

The comparison with HIO-derived EC cells provides important insight into the transcriptional identity of SC-SICs. One possible explanation for the differences between SC-SICs and primary intestinal EC cells is that SC-SICs represent developmentally immature EC cells. However, EC cells generated from pluripotent stem cells through intestinal organoid differentiation expressed intestinal EC-enriched genes at levels comparable to or exceeding those of primary intestinal EC cells. Furthermore, the reduced expression of these genes in SC-SICs persisted following transplantation and extended culture. Although differences in developmental maturity, tissue environment and differentiation conditions may contribute to these observations, our findings suggest that the differentiation context is an important determinant of serotonergic endocrine identity. The acquisition of a serotonergic phenotype during pancreatic differentiation therefore does not, by itself, establish intestinal lineage specification.

The developmental origin of SC-SICs remains unresolved. A late bifurcation from a shared endocrine progenitor (Veres et al., 2019) and incomplete lineage specification (Augsornworawat et al., 2023) have both been proposed. A reconstructed lineage tree placed the *TPH1*-expressing cluster and the β-like cluster downstream of the same stage 5 endocrine cluster (Weng et al., 2020; Figure 1b). A recent analysis identified cells expressing markers of both SC-β cells and SC-SICs and inferred a divergence toward the two populations (Sanchez-Castro et al., 2026). Whether individual progenitors give rise to both populations cannot be determined from these trajectories. A related question is whether cells resembling SC-SICs arise during human pancreatic development. Serotonin-producing cells in the fetal pancreas have been proposed to represent a transient pre-β cell population (Zhu et al., 2023). A spatial analysis of the developing human pancreas at 8-17 weeks post-conception did not detect *SLC18A1* or *LMX1B*, and the authors proposed that the serotonergic program in SC-islets may arise through aberrant gene activation in culture (Jing et al., 2026). In the two fetal pancreas datasets we examined, endocrine progenitors had the highest serotonin pathway scores, yet their G3 scores fell within the central 95% of scores for expression-matched random gene sets. Expression of serotonin pathway genes during pancreatic differentiation may therefore account for some of the resemblance to SC-SICs. We found little evidence that fetal endocrine progenitors expressed the broader SC-SIC program at unusually high levels.

The lower expression of intestinal EC cell genes in SC-SICs persisted even when both SC-islets (Augsornworawat et al., 2020) and human intestinal organoids (HIOs) (McCauley et al., 2023) were transplanted under the kidney capsule of mice. HIO differentiation proceeds through mid-hindgut progenitors, whereas SC-islet differentiation proceeds through pancreatic progenitors. The contribution of these different developmental routes is difficult to separate from that of the surrounding tissue, particularly because the HIO graft data came from a single study. Culture conditions can also affect the proportion of cells expressing individual EC cell markers. In one protocol, the decline in the proportion of *SLC18A1*-positive cells depended on the presence of ZM447439 in the stage 7 medium (Balboa et al., 2022). After transplantation, cell-type conversion, survival, proliferation and differential cell recovery could each contribute to changes in cell proportions, and our data cannot distinguish among these possibilities. Despite the variation in SC-SIC abundance, SC-SICs continued to express G1 at lower levels and G3 at higher levels than intestinal EC cells at every transplantation and extended-culture endpoint examined.

We selected candidate regulators whose target scores differed in the same direction in SC-islets and intestine. The comparison of other adult islet endocrine cells with β cells generally agreed in direction with the SC-SIC versus SC-β comparison, although several differences were small. Some regulons may therefore distinguish β cells from other endocrine cells more generally. The screen provided limited evidence for specific associations with either G2 or G3 and cannot establish whether the candidate regulators promote one identity, restrict another, or both. After deletion of *Isl1* in mouse pancreatic endocrine cells, more of the islet area stained positive for *SLC18A1* and serotonin (Misra et al., 2026). In human stem cell differentiations, loss of *ISL1* increased the proportion of *SLC18A1*-positive cells and decreased the proportion of SC-β cells (Liu et al., 2025). Loss of *PDX1* or *PAX6* also increased the proportion of *SLC18A1*-positive cells among endocrine cells (Liu et al., 2025). These perturbations were not designed to test our predictions. Our reanalysis of the *CDX2* knockout study (Zhu et al., 2023) suggests that *CDX2* may influence both SC-SIC abundance and gene expression within the remaining SC-SICs. However, changes in gene expression may themselves affect cell-type assignment by label transfer. With one library per genotype, we cannot distinguish the effect of *CDX2* loss from differences between the two preparations. Repeating the *CDX2* comparison in independent clones and cell lines would test whether the differences in SC-SIC proportion and gene expression are reproducible.

The effects of serotonin released by SC-SICs on other SC-islet cells remain unknown, and studies of primary islets provide only a partial guide. In human islets, serotonin released by β cells in response to elevated glucose reduces glucagon secretion through 5-HT1F receptors on α cells (Almaça et al., 2016). Effects on insulin secretion differed between islets from donors with and without type 2 diabetes (Bennet et al., 2015). In SC-islets, we detected transcripts for serotonin synthesis and vesicular transport together more frequently in SC-SICs than in other endocrine cells. These data do not tell us how much serotonin each cell type releases. The effects of removing SC-SICs could therefore differ from those of inhibiting serotonin synthesis alone. Comparing SC-islets depleted of SC-SICs with SC-islets derived from *TPH1* knockout hPSCs could help distinguish serotonin-dependent effects from other contributions of SC-SICs. Measuring serotonin content and release alongside insulin and glucagon secretion would be important in this comparison, as would determining whether loss of *TPH1* alters SC-SIC formation or identity.

The datasets and our analytical choices impose several limitations. Tissue source, age and assay were partly confounded with cell type. Some studies profiled nuclei and others whole cells, limiting comparisons of transcript detection. Published labels defined SC-SICs and intestinal EC cells using different criteria across studies. Our main model treated donors and samples as observations, with study as a correlated block. Fewer than half of the differentially expressed genes remained significant when studies were approximated as replicates, so conclusions about individual genes depend on the assumed unit of replication. We therefore place greater weight on expression differences that recurred across studies. Several transplantation comparisons shared one in vitro baseline. Three of the eight graft endpoints were represented by single samples and a fourth pooled three graft samples. Only one study provided chromatin accessibility data after transplantation (Augsornworawat et al., 2023). RNA and chromatin measurements cannot establish protein abundance, synapses, serotonin release or cell function.

We use the term SC-SICs to describe the serotonergic phenotype of these cells without implying intestinal EC cell identity. When comparing differentiation protocols, a decrease in the proportion of cells expressing EC cell markers need not indicate a loss of the SC-SIC transcriptional state. Assessing both the abundance and transcriptional identity of SC-SICs may therefore help distinguish changes in cell composition from changes in marker expression during SC-islet differentiation.

## RESOURCE AVAILABILITY

## Lead contact

Requests for further information and resources should be directed to and will be fulfilled by the lead contact, Jeffrey R. Millman.

## Materials availability

This study did not generate new unique reagents.

## Data and code availability

Table S1 lists the accessions for the source datasets.

The workflow uses these processed files to calculate the values plotted in Figures 1C-E, 2-5 and S1-S7. It also downloads MSigDB gene sets and two supplementary gene lists used in Figure 3D. The Methods and the upstream documentation in the code archive describe how we prepared the input files, including read alignment and gene counting with Cell Ranger for selected studies. The workflow does not repeat those steps.

Any additional information required to reanalyze the data reported in this paper is available from the lead contact upon request.

## ACKNOWLEDGMENTS

This work was funded by the NIH (R01DK114233, UG3DK142188) and the Anita Palmer Corbin Trust to J.R.M. Further support was provided by the Washington University Diabetes Research Center (P30DK020579). This publication is solely the responsibility of the authors and does not necessarily represent the official view of the NIH or any other funder. K.B. was supported by the Bill & Melinda Gates Foundation through the Gates Millennium Scholars Program. M.I. was supported by a Rita Levi-Montalcini Postdoctoral Fellowship in Regenerative Medicine and the NIH (T32DK007120). We thank Camryn Moore (Washington University) for early insights into this project and Erika Brown (Washington University) for helpful feedback on the manuscript.

## AUTHOR CONTRIBUTIONS

K.B., M.I., and J.R.M. designed the study. K.B. wrote the manuscript. J.R.M. supervised the work and acquired funding. K.B. performed the computational analyses, with contributions from M.I. and E.E.S.-C. All authors read and approved the manuscript and had the opportunity to provide feedback.

## DECLARATION OF GENERATIVE AI AND AI-ASSISTED TECHNOLOGIES IN THE WRITING PROCESS

During the preparation of this work, the authors used Claude (Anthropic) and ChatGPT (OpenAI) to improve the readability, organization and language of the manuscript. The authors reviewed and edited the content as needed and take full responsibility for the content of the publication.

## METHODS

### Study cohort and cell-type annotations

We analyzed 10x Genomics single-cell and single-nucleus RNA sequencing data from 15 human studies (Augsornworawat et al., 2020, 2023; Balboa et al., 2022; Bandesh et al., 2026; Burclaff et al., 2022; Du et al., 2022; Egozi et al., 2021; Elmentaite et al., 2020, 2021; Fasolino et al., 2022; Hickey et al., 2023; McCauley et al., 2023; Siehler et al., 2024; Wang et al., 2020; Yu et al., 2021a; Zhu et al., 2023). The cohort included six studies of primary intestine, one of HIO grafts, six of SC-islets and two of adult islets (Figure 1A,B, Table S1). We counted Elmentaite 2020 and 2021 as one study except for classifier fitting and testing (Supplemental Note 1) and where specified in the figure legends. We excluded the seven pediatric donors with Crohn’s disease in Elmentaite 2020 from all analyses. We used existing data and performed no new human or animal experiments.

Table S1 lists the study accessions and links each dataset to its sources (Holloway et al., 2021; Hung et al., 2021; Kaestner et al., 2019; Singh et al., 2023). These include the fetal intestinal libraries first deposited by Holloway and Hung and used in Yu 2021a, the companion study by Singh for McCauley 2023 and the Human Pancreas Analysis Program (HPAP) donor records described by Kaestner for Fasolino 2022. Table S12 lists the SC-islet samples and comparison groups. Table S13 specifies the units of analysis and eligibility criteria for each panel.

We mapped the published cell-type labels to the populations in Table S1 and used the differentiation stages defined by each study. SC-islet cells were eligible if their published labels mapped to a named population and they were included in the quality-controlled cell set of the original study. For the Augsornworawat 2023 endpoint analyses, all nuclei with endpoint labels were included instead. Cycling or proliferating cells were counted within their parent population, except in summaries of mature endocrine composition.

For Elmentaite 2020, classifier fitting used the broad EEC label (419 cells), and Gut Cell Atlas labels were used in all other analyses. Six *INS*-positive cells labeled as other EECs were included in Figure 1D but excluded from the intestinal other-EEC reference population in Figure 2 and subsequent gene-group analyses. Adult islet reference cells came from control or nondiabetic donors aged 21-66 years.

In addition to the 15 studies, we used WS4corr cells (GSE139535; Maxwell et al., 2020) as the in vitro baseline for Augsornworawat 2020 WS4corr grafts, SC-islets profiled by inDrops (Veres et al., 2019), adult brain nuclei (Siletti et al., 2023) and two fetal pancreas datasets (Olaniru et al., 2023; Yu et al., 2021b). We analyzed a separate *CDX2* knockout dataset from Zhu 2023 as described below.

### RNA counts and quality control

Reads from Elmentaite 2020 and 2021, Burclaff 2022, Wang 2020, Yu 2021a, McCauley 2023, the six SC-islet studies, the two adult-islet studies and Olaniru 2023 were recounted with Cell Ranger 9.0.1 and the GRCh38-2024-A reference. SC-islet graft reads were aligned to a combined human-mouse reference. We retained human genes and included only cells with more than 80% of counts assigned to human genes. McCauley 2023 HIO graft reads were mapped to the human reference only. We used deposited counts for Hickey 2023 (Dryad), Egozi 2021 (Zenodo), Veres 2019, Siletti 2023 (CELLxGENE) and Yu 2021b (OMIX236).

Hickey 2023, Augsornworawat 2023, the Zhu 2023 knockout comparison and Siletti 2023 used nuclei for RNA sequencing. The other datasets used whole cells. All chromatin measurements were from nuclei.

We excluded adult islet reference cells and knockout nuclei undergoing label transfer if they had fewer than 200 detected genes or if the fraction of mitochondrial unique molecular identifiers (UMIs) exceeded the capture-specific threshold min(50%, max(20%, median + 3 × 1.4826 × MAD)), where MAD is the median absolute deviation. We used scDblFinder 1.24.10 to call doublets by capture in a subset of the recounted datasets. No figure uses these calls, and no cells were excluded on their basis.

Counts for duplicate gene symbols were summed for ambient-RNA correction, adult-islet profiles and per-study profiles in Figure 4. Duplicate symbols were excluded from the shared SC-islet pseudobulk, which retained 38,563 of 38,606 genes. Outdated gene symbols among the Hickey 2023 and Egozi 2021 regulon targets were converted to current HGNC symbols.

We estimated ambient RNA separately for each capture using SoupX 1.6.2 (Young and Behjati, 2020). We used published cell-type labels as clusters and estimated the ambient RNA profile from droplets outside the analyzed cell set containing 1-100 UMIs. The Hickey 2023 and Egozi 2021 deposits included unfiltered droplets. We used SoupX-corrected counts for transcript detection in Figure 1D and for graft expression comparisons. We used uncorrected counts for extended-culture comparisons and for Veres 2019. SoupX correction failed for one adult-islet library (208 cells) and one Balboa 2022 3-month graft capture. The adult-islet library was excluded from corrected profiles, whereas the Balboa 2022 capture was retained without correction in its pooled profile.

### SC-islet embeddings and serotonin pathway transcripts

Counts for Figure 1C were normalized to 10,000 per cell and log transformed using Seurat 5.5.1 (Hao et al., 2024). We calculated 20 principal components using 2,000 variable genes. For studies with multiple samples, we used Harmony to adjust the components for sample-level differences. Uniform manifold approximation and projection (UMAP) was run with 30 neighbors, a minimum distance of 0.3, cosine distance and 500 epochs.

For Figure 1D and Table S2, cells were pooled by study and population, with at least 30 cells required per pool. A transcript was considered detected at a SoupX-corrected count ≥ 0.5. Adult-islet donors were pooled within each study, β-cell subtypes were combined, and proliferating α cells were included with other α cells. Intestinal summaries used the published labels. Studies with only broad EEC labels were excluded. We averaged the study percentages with equal weight for each study in the last column of Figure 1D.

### Four-marker score and EC cell classification

We fitted the four-marker EC cell classifier (Table S3) to intestinal EECs without using EC-specific labels. Published EEC labels were used to select 1,164 fitting cells from five groups in four primary intestinal studies (Burclaff 2022, Elmentaite 2020, Wang 2020 and Yu 2021a). Marker standardization parameters and the score cutoff were estimated from these cells.

Uncorrected counts for *TPH1*, *SLC18A1*, *FEV* and *LMX1A* were transformed to ln(1 + CPM), where CPM is counts per million. Each gene was standardized within the fitting cells, and the four z-scores were averaged to obtain the score. A two-component Gaussian mixture with equal variance was fitted using three deterministic starts and equal cell weights. Among converged fits, the fit with the highest likelihood yielded a cutoff of 0.482, at which membership in either component was equally probable. Cells with scores at or above this cutoff and at least two detected markers were considered candidate EC cells.

EC cell classification also required support from a 25-nearest-neighbor graph constructed within each deposited dataset or fitting group. The graph used up to 20 singular-vector components of the 250 most variable genes, selected after excluding genes detected in fewer than 1% or more than 99% of cells in the group. We ranked genes by variance in ln(1 + CPM) expression and standardized the selected genes. We built separate graphs for the fetal and adult Elmentaite 2021 deposits. A hypergeometric test compared the number of candidate neighbors for each cell with the candidate prevalence among all other cells in its group. Support required a within-group Benjamini-Hochberg-adjusted p ≤ 0.05. No cells were classified as EC cells in groups containing at most 25 cells or fewer than two candidates.

The fitted classifier parameters were applied without modification to the test datasets from Elmentaite 2021, Egozi 2021, Hickey 2023 and McCauley 2023 and to all other datasets. Donors in the Elmentaite 2021 test datasets did not overlap with those in the Elmentaite 2020 fitting data. We used the score cutoff alone for Figure 1E. Full classification in Figure S1E also required at least two detected markers and neighborhood support.

For the integrated embedding (Figure S1C,D), 3,000 variable genes were selected after excluding the four markers. We adjusted 30 principal components for study using Harmony (theta = 2, lambda = 1, sigma = 0.1) and then computed UMAP using the same settings as in Figure 1C. Louvain clustering was performed with k = 20. We selected a resolution between 0.1 and 2.0 that maximized the number of distinct EEC reference identities recovered, with at least 15 cells per cluster. Each cluster was annotated using the highest-scoring reference gene set (Table S14) supported by a one-versus-rest Wilcoxon marker (adjusted p < 0.05). Reference sets without marker support were excluded from consideration, and clusters without a supported reference set remained unassigned.

### Expression correlations across endocrine populations

For Figure 2A, we calculated Spearman correlations between differences in pooled log2(1 + CPM) expression across shared genes. We compared SC-SICs with other SC endocrine cells within each study. For SC-β and SC-α cells, we excluded SC-SICs from the comparator populations. Primary intestinal EC cells were compared with other terminal intestinal EECs, and HIO graft Endocrine_1 cells with pooled Endocrine_2 cells. For each study-pooled signature, at least 20 cells were required in each comparison group. Of the 21,520 shared genes, we retained those with log2(1 + CPM) ≥ 1 in at least one of the two populations in each of the two contrasts being correlated (11,516-14,318 genes per comparison).

We used three intestinal-study reference signatures, averaging Elmentaite 2020 and 2021 into one reference. Figure 2A shows the median correlation across these references. When evaluating an intestinal signature, we used only the other two references.

We also correlated the median fold change of each gene across studies with the median intestinal EC cell signature across the three intestinal studies, with and without 18 label-defining markers (Table S14). After excluding these markers, the correlation with intestinal EC cells was ρ = 0.26 for SC-SICs, −0.05 for SC-α cells and 0.04 for SC-β cells.

For Figure 2B, we calculated Pearson correlations between individual profiles and the mean profiles of primary intestinal EC cells, adult islet β cells and adult brain serotonergic neurons (Siletti et al., 2023). We included ten SC-islet samples after pooling the two Zhu 2023 samples, 22 primary intestinal EC cell units, three HIO graft samples, 22 adult islet donors from Fasolino 2022 and Bandesh 2026 and three adult brain donors from Siletti 2023. Profiles required at least 10 cells or nuclei per population and at least 30 nuclei per brain donor.

We normalized counts by the trimmed mean of M values (TMM) across the profiles in Figure 2B and converted them to log2 CPM with a prior count of 1. For each profile, we used a loess fit relative to the gene-wise mean across all profiles to remove dependence on log10 gene span. Genes were retained if their mean log2 CPM was ≥ 1 or their maximum was ≥ 4. We calculated Pearson correlations using 2,000 variable genes. Reference means excluded the brain donor, intestinal unit or islet donor being evaluated. *TPH2* and *SLC6A4* expression values were obtained from the same normalized profiles (Table S4). The SC-SIC-minus-SC-β difference was computed within each of the ten SC-islet samples and averaged across them.

### Differential expression and sensitivity analyses

We compared intestinal EC cells (33 donors) and SC-SICs (11 samples) by differential expression analysis of 44 pseudobulk profiles. Intestinal segments from the same donor were pooled. Only genes measured in every profile were eligible. After excluding mitochondrial and ribosomal-protein genes, we applied edgeR filterByExpr (Chen et al., 2025) to ten pooled profiles, one per intestinal dataset or SC-islet study, retaining 14,974 genes (Figure 2C, Table S5).

We normalized the data using TMM and ran two rounds of voom and duplicateCorrelation with nine study blocks. The Figure 2C model had three intestinal blocks from four datasets (Elmentaite 2020 and 2021 formed one block) and six SC-islet blocks from six studies. Differential expression was assessed using limma (Ritchie et al., 2015) empirical Bayes tests with Benjamini-Hochberg correction (FDR < 0.05) and no fold-change threshold.

We refitted the Figure 2C model twice, retaining the same genes, profiles and blocks. In the first analysis, we applied SoupX correction to each intestinal capture and SC-islet sample. In the second, we excluded intestinal EC cells with > 2% of reads from enterocyte, colonocyte or goblet markers and SC-SICs with > 5% of reads from *INS*, *IAPP*, *GCG*, *SST*, *PPY* or *GHRL*. We also evaluated the original test statistics on seven degrees of freedom (nine blocks minus two). Table S5 gives the number of genes that fell below the twofold threshold in each refit and the number that remained significant in the same direction in both.

### Gene groups and pathway enrichment

We classified genes as SC-SIC-enriched if pooled log2(1 + CPM) expression was higher by at least 1 in SC-SICs than in other SC endocrine cells in at least five of six studies. We required at least 20 cells in each group. Genes were considered EC-enriched if the difference in pooled log2(1 + CPM) expression of EC cells over other EECs was at least 1 in all three intestinal studies. Differences were calculated separately for Elmentaite 2020 and 2021 and then averaged. Genes not measured in a study were considered not enriched in that study.

The main groups contained 28, 34 and 84 genes (G1, G2 and G3, respectively). G1 (Figure 2D, Table S3) comprised EC-enriched genes with significantly higher expression in intestinal EC cells than in SC-SICs. G2 comprised EC-enriched genes that were also SC-SIC-enriched but did not have significantly higher expression in intestinal EC cells than in SC-SICs. G3 comprised SC-SIC-enriched genes that met the intestinal EC cell enrichment criterion in at most one intestinal study and had significantly higher expression in SC-SICs than in intestinal EC cells. EC-enriched genes meeting neither the G1 nor G2 criteria remained unassigned.

The mixed-category sensitivity analysis included 61 G1-like and 35 G2-like genes that met the intestinal enrichment criterion in exactly two studies and otherwise satisfied the G1 or G2 criteria, respectively. These genes were added to their corresponding groups only for the sensitivity analysis in Figure S3 (Table S14). Of the 35 G2-like genes, 16 had significantly higher expression in SC-SICs and were also added to the expanded G3 list.

We tested for gene set enrichment (Figure 2E) using clusterProfiler (Wu et al., 2021) and ReactomePA with Gene Ontology (GO) biological process (Ashburner et al., 2000), Reactome (Milacic et al., 2024), and MSigDB Hallmark and C8 gene sets (Liberzon et al., 2015; Subramanian et al., 2005; MSigDB 2026.1, human C8 collection). We applied the Benjamini-Hochberg correction to p values from one-sided hypergeometric tests separately for each combination of gene list and gene-set collection. Adjusted p < 0.05 was considered significant. Enrichment tests were restricted to gene sets containing 10-500 genes, using the 14,974 genes tested for differential expression as the background (14,841 Entrez-mapped genes for Reactome). GO terms were obtained from org.Hs.eg.db and Reactome pathways from reactome.db.

### Expression across studies and comparison with intestinal organoid grafts

For Figure 3A, counts were summed within each sample or donor and cell population, transformed to log2(1 + CPM), and summarized by the median across genes in each group. Profiles required at least 10 cells (at least 30 nuclei for brain donors). For study-level expression (Figures 3B, 3C and S2), counts were summed within each study and population and transformed to log2(1 + CPM). The brain profiles in Figure 3A included serotonergic, dopaminergic and thalamic GABA neurons from the same three donors as in Figure 2B and oligodendrocytes from two of them.

For each G1 gene, we asked whether expression in every SC-islet study was lower than in every primary intestinal study (Figure 3B). We applied the converse criterion to the 28 G3 genes with the largest expression differences (Figure 3C, Table S6).

For the three-way comparison of HIO graft EC cells, primary intestinal EC cells and SC-SICs (Table S6), we required at least 10 cells per donor or sample and cell population. We used TMM normalization, a prior count of 1 and the gene-span adjustment described for Figure 2B. We retained 11,496 of 17,826 protein-coding genes with mean log2 CPM ≥ 2 in at least one of the three populations.

For each gene, we calculated the mean expression in each study and averaged the study means within each population. Mean expression in SC-SICs had to be at least twofold higher or lower than in both primary intestinal EC cells and HIO graft EC cells. The two intestinal means had to be closer to each other than either was to the SC-SIC mean. In each of the three HIO graft samples, expression had to be closer to the primary intestinal EC cell mean than to the SC-SIC mean. We counted Elmentaite 2020 and 2021 as one study. For genes with higher expression in SC-SICs, at least five of the six SC-islet study means had to exceed every primary intestinal study mean. We reversed this criterion for genes with lower expression in SC-SICs. We then assessed whether expression in other SC endocrine cells differed at least twofold from both other intestinal EECs and other HIO endocrine cells in the same direction as in SC-SICs (Table S6).

We counted the genes in each group that met the inclusion criteria for five published lists from four studies (Fiancette et al., 2026; Jing et al., 2026; Liu et al., 2025; Schmidt et al., 2024) (Table S7). Figure 3D shows the three SC-SIC lists from Liu 2025 and Fiancette 2026 alongside the corresponding SC-β lists. For Liu 2025, top-ranked genes had a z score above 2 in the *TPH1*+ *SLC18A1*+ or SC-β program of H1- and HUES8-derived SC-islets. For Fiancette 2026, top-ranked genes were the first 500 markers of the *SLC18A1*+ or β-cell cluster, defined separately for H1 and H3 cells.

### Fetal pancreas and adult brain comparisons

We scored G3 and three serotonin pathway genes (*TPH1*, *DDC* and *SLC18A1*) in the cell types defined by Olaniru 2023 and Yu 2021b (Figure S4A, Table S8). Olaniru 2023 labels were taken from the published web viewer, and the Yu 2021b endocrine progenitor labels EP1 to EP4 were pooled. Counts were summed within each specimen or embryo and cell type, then converted to log2(1 + CPM) for profiles with at least 10 cells. G3 was scored on its 74 genes matched by gene symbol in both studies.

We calculated mean log2(1 + CPM) across the genes in each set. We then subtracted the average of the corresponding means for 500 matched random gene sets. Random sets had the same size, with individual genes matched using 25 bins of average expression across cell types and G1, G2 and G3 genes excluded.

For Figure S4B, we pooled neuron clusters from the Siletti 2023 atlas according to their annotated neurotransmitter, assigning monoamines and acetylcholine first, followed by glycine, GABA with glutamate, GABA and glutamate. We also included cell types from one midbrain dissection (periaqueductal grey and dorsal raphe). Populations were retained if at least two donors each had at least 30 nuclei of that population. We calculated the median log2(1 + CPM) across genes in each group for each donor and population and then took the median across donors (Table S8).

### Transplantation and extended culture

We compared the mature endocrine composition of 17 graft samples with that of 12 in vitro samples from the same cell lines (Figure 4A, Table S12). We excluded progenitor, polyhormonal, off-target, nonendocrine and cycling cells. Figure S5 shows individual samples. For gene expression, we analyzed eight transplantation comparisons and three extended-culture comparisons, including four extended-culture endpoint samples (Figure 4B, Table S9).

We used the three stage 7 week 0 samples as the baseline for the Balboa 2022 1-month and 3-month grafts and for week 6 in culture. Both 6-month graft comparisons used the week 3 baseline. We pooled counts within each cell population across the three 3-month graft samples to form one endpoint for Figures 4A,B and S6A,B. We kept the samples separate in Figure S5.

For Augsornworawat 2023, we used graft-dataset labels for the three graft pools (three grafts from three mice per pool) and extended-culture labels for the culture analyses. The graft baseline was the average of SC-islet 1, SC-islet 2 and stage 6 week 2. The two extended-culture endpoints shared the stage 6 week 2 baseline. For Du 2022, the baseline was the only sequenced in vitro sample (stage 6 day 2).

For the graft comparisons, we used SoupX-corrected counts for both the graft and in vitro samples, with the Balboa 2022 exception described above. We used uncorrected counts for extended culture. We required at least 20 cells per sample and cell population for pseudobulk profiles. We calculated log2(1 + CPM) without downsampling, using counts across 14,974 genes as the denominator except for the Veres 2019 cholesterol comparison, which used 13,636 genes.

For each gene, we subtracted the mean expression in primary intestinal EC cells from its expression in each sample (Figure 4B). We used uncorrected counts for the intestinal reference and weighted the three studies equally after averaging Elmentaite 2020 and 2021. For each gene group, we calculated the median difference across genes within a sample and averaged the medians across samples at each endpoint.

For Figure S6A, we calculated the fraction of SC-SICs and SC-β cells at or above the four-marker score cutoff in each sample, using all cells of each type and the total counts per cell for normalization. We weighted samples equally and omitted the marker-count and neighborhood requirements. We also calculated the change in mean pseudobulk log2(1 + CPM) from baseline to endpoint and averaged the changes across the four markers.

For Figure S6B, we calculated the median expression change across 26 of the 27 genes in the Reactome Cholesterol Biosynthesis pathway (release 96, R-HSA-191273). *IDI2* was absent from the 14,974-gene universe. We also used the Zhu 2023 day 21-39 and Veres 2019 stage 6 week 0-5 culture comparisons, without downsampling. Individual genes were marked if there were at least two earlier-later sample pairs, an absolute mean change ≥ 0.5 and a consistent direction of change across all pairs.

### Promoter and distal chromatin accessibility

Transcription start site annotations were obtained from GENCODE v44 for Augsornworawat 2023 and Hickey 2023 and from hg19 NCBI RefSeq for Zhu 2023. Zhu 2023 used deposited hg19 binary 500-bp peaks. Promoter peaks were defined as peaks within 2 kb of any transcription start site. Distal peaks were defined as peaks within 50 kb of a transcription start site, excluding all promoter peaks.

Promoter profiles covered 31,239 genes in Augsornworawat 2023 (28 G1, 34 G2 and 83 G3 genes), 24,509 in Zhu 2023 (27 G1, 33 G2 and 83 G3) and 29,148 in Hickey 2023 (27 G1, 34 G2 and 77 G3). The Augsornworawat 2023 distal sets contained 28 G1, 34 G2 and 84 G3 genes.

Chromatin accessibility CPM values were calculated using the total number of accessible events in each profile as the denominator. We averaged log2(1 + CPM) across 20 seeded thinning draws. Promoter accessibility was centered on the median across genes with promoter peaks in each profile. For Figures 4C and S6C, centered values were back-transformed as 2 raised to the centered value and multiplied by 100, yielding accessibility relative to the reference median across genes with promoter peaks in the same profile (100%).

For Augsornworawat 2023, stage 6 weeks 2-4 and months 6 and 12 in Figure 4C were analyzed with extended-culture labels, with proliferating α cells excluded. For each cell population, we downsampled the week 2-4 profiles to the lowest sequencing depth among those three weeks. We used the same target depth for the month and graft profiles, leaving profiles with lower depth unchanged. Graft-dataset labels were used for the median across the three graft pools.

For the other comparisons in Figures 4C and S6C, profiles of each cell population were matched to the lowest sequencing depth across the days or regions compared. Zhu 2023 contributed days 21, 32 and 39. The six Hickey 2023 chromatin donors were pooled, and ECs were compared with other EECs (D, I, K, L, Mo and S) in the small intestine (duodenum, jejunum and ileum pooled) and colon.

Changes in chromatin accessibility after transplantation were assessed in the three Augsornworawat 2023 graft pools (three grafts from three mice per pool) relative to three in vitro baseline samples. Depth matching was performed separately for each graft pool, cell type and accessibility window (promoter or distal). Only baseline profiles were downsampled, to the graft pool depth, which was the lowest in every comparison. We used the graft-dataset cell-type labels and calculated the change for each gene as graft log2(1 + CPM) minus the mean of its three baseline values. We subtracted the median change across all genes from the median change across genes in the group and expressed the difference d as 100 × (2^ d − 1) for distal peaks (Figure 4D) and promoters (Figure S6D).

For each cell type, graft pool and window, we compared each group with 10,000 random gene sets matched for size and the number of genes in each baseline-accessibility decile. Genes belonging to the tested group were excluded from its random sets, and random-set changes were centered using the same procedure. Group medians above or below the 2.5th-97.5th percentile range of random-set changes were classified accordingly. For each cell type, graft pool, gene group and window, we calculated absolute deviations from the median of the random sets. We defined k as the number of random sets with an absolute deviation at least as large as the observed deviation. The two-sided empirical p value was (1 + k)/10,001.

### Transcription factor expression and regulon analysis

RNA expression was assessed for 34 transcription factors (Figure 5A) using sample-level cell-population profiles containing at least 20 cells. The eight Elmentaite 2020 samples were pooled, and each of the three HIO graft libraries formed one sample. We used binomial thinning to downsample profiles with more than 569,504 molecules to that depth and left shallower profiles unchanged. We calculated log2(1 + CPM) using the library size of each draw and averaged values across 20 draws. Profiles were averaged within studies, with equal study weights for SC-islet and adult-islet comparisons. The 34 transcription factors were grouped according to their reported expression and roles associated with EC cells and SC-SICs, endocrine cells, islet cells or intestinal cells. Elmentaite 2020 and 2021 were averaged into one row.

We inferred 12 gene regulatory networks from six SC-islet, four intestinal and two adult-islet datasets using pySCENIC 0.12.1 (Van de Sande et al., 2020), GRNBoost2 and cisTarget v10. In each of five runs, we sampled equal numbers of cells from each population within each sample, using 80% of the smaller population up to 250 cells per population. We retained transcription factor-target links recovered in at least three runs. We analyzed targets positively (+) and negatively (−) correlated with the factor separately, requiring at least ten retained targets per regulon (Figure 5B, Table S10).

We calculated AUCell scores using auc_threshold = 0.05 and required at least ten measured targets and at least 50% target coverage. We compared each regulon with 100 random gene sets of the same size, matched using 5 × 5 bins of expression and detection. We performed two-sided matched tests within each study without correction across the 1,113 regulons. We determined direction from the median study effect.

SC-SIC-minus-SC-β target score differences were calculated for each study after averaging samples. The study used to infer each network was excluded from its evaluation. A regulon was considered reproducible within a network if every scored SC-islet study showed a difference in the same direction (nonzero sign) with matched p < 0.05. At least five SC-islet studies were required. Every eligible intestinal study other than the source study also had to show a scorable EC-minus-other-EEC difference in the same direction. Effects from Elmentaite 2020 and the fetal and adult Elmentaite 2021 datasets were averaged to represent one study. All three datasets were excluded from evaluation of networks inferred from any of them.

We evaluated each transcription factor separately for each predicted target type. We required reproducible effects in the same direction in at least two networks and in at least half of all networks containing a regulon for that factor and target type. Selection depended on SC-islet and intestinal effects for all networks, including the two inferred from adult islets. The adult-islet and HIO graft EC cell comparisons followed selection. We averaged adult-islet effects across the two studies unless one had supplied the network, in which case we used only the other study. We averaged HIO effects across the three graft samples without calculating a matched-null p value.

For each regulon, SC-islet and intestinal effects were summarized separately by the median across the scored studies. In Figures 5B and S7A, each entry represents the median effect across all corresponding regulons, including those that did not meet the reproducibility criterion. Adult-islet effects are presented as other endocrine minus β cells. For Figure 5C, Spearman correlations between SC-islet effects and intestinal or adult-islet effects were calculated across the 26 entries in Figure 5B.

For Figure S7B, we combined the targets of reproducible regulons for each transcription factor and target type. The β-side set comprised 86 genes with pooled SC-SIC-minus-SC-β log2 fold change ≤ −1 in at least five of six studies, selected from the 14,974 tested genes after excluding the SC-SIC-enriched set (20 cells were required per side). The background for expression-matched G2-versus-G3 tests comprised the 118 G2 and G3 genes, whereas β-side tests used all 14,974 tested genes.

We also tested groups of transcription factors as modules when their pooled targets overlapped (Jaccard index ≥ 0.25) and their effects were in the same direction. Three modules were identified, one containing four factors and two containing two factors each, adding five tests. Benjamini-Hochberg correction was applied across all 50 one-sided exact expression-matched tests.

### Cell-type assignment and expression in the *CDX2* knockout study

We analyzed day 21 SC-islet nuclei from one wild-type library and one *CDX2* knockout-clone library in GSE202493 (Figure 5D,E; Zhu et al., 2023). We recounted reads, including intronic reads, with Cell Ranger 9.0.1 and GRCh38-2024-A. After quality control, 18,473 of the 20,433 Cell Ranger nuclei were retained. All 12,615 nuclei in the deposited matrix were included in this set and were used in Figures 5D, 5E, S7C and S7D.

We transferred published cell-type labels from the all-stage GSE202497 reference (Zhu et al., 2023) using scanpy 1.10.0 (Wolf et al., 2018). The all-stage reference contained 25,675 cells. Reference and query genes were matched using Ensembl IDs across the 38,606 genes counted on GRCh38-2024-A. Counts for shared genes were normalized to 10,000 per nucleus and log transformed. We selected 2,000 variable genes from the reference using scanpy highly_variable_genes (flavor = ‘seurat’). Expression values were standardized using the reference means and standard deviations and clipped at ±10.

We assigned labels by majority vote among 30 nearest neighbors in 50 reference principal components. Nuclei remained unassigned if the vote proportion was below 0.6 or the number of detected genes was below the minimum among reference cells (1,194).

For Figure S7C and Table S11, we calculated the proportions of SC-SICs, SC-α, SC-β, SC-δ and ENP3 cells relative to their combined total. Unassigned, PP1, PP2 and ENP1 nuclei were excluded. Published proportions were measured from the bar heights in Zhu 2023 Figure 5D.

For Figures 5D and 5E, we tested the four EC cell markers, the remaining G2 genes and G3 (4, 30 and 84 genes, respectively, all measured) separately in SC-SICs, SC-β cells and SC-α cells. We downsampled the deeper genotype-level pseudobulk profile and averaged knockout-minus-wild-type differences in log2(1 + CPM) across genes in each set and across 20 draws. For each nucleus, we calculated the percentage of the measured genes in each set with detectable transcripts. Differences in gene detection were calculated within strata defined by RNA-depth deciles and weighted by the number of knockout nuclei in each stratum.

For each cell type, knockout-minus-wild-type effects were compared with the 2.5th-97.5th percentile range of effects from 500 expression-matched random gene sets, without correction for multiple testing. The random gene sets had the same size as the tested set and were matched for pooled expression (20 quantile bins plus a bin for genes with zero expression). Genes in the named sets were excluded from the random sets.

For Figure S7D, we tested each reproducible regulon associated with the Figure 5B regulators if at least five targets were detected in ≥ 5% of SC-SIC nuclei. Each regulon was compared with 500 random gene sets matched gene by gene for expression, excluding its own targets and genes in the named sets. The median random-set expression difference was subtracted from the SC-SIC pseudobulk expression difference for each regulon. For the two reproducible *CDX2*(+) regulons, the one-sided fraction of random effects at or below the regulon effect was also calculated. The same fraction was calculated for the union of their targets (45 genes, Table S11).

### Statistical units, software and reproducibility

For comparisons across samples or donors, the biological sample or donor was the unit of analysis (Table S13). Samples from one study were not necessarily independent differentiations. We did not test the summaries pooled across samples in Figures 3B, 3C and S2. The random-set tests of Figures 4D and S6D, the knockout tests of Figures 5D, 5E and S7D and the per-study matched regulon tests of Figures 5B and S7A were not corrected for multiple testing.

Table S15 lists software versions, analysis parameters and random seeds. The public code uses R 4.6.1, Python 3.13 and Snakemake 9.23.1. The workflow refits the four-marker classifier and generates the analytical panels from Figure 1C onward. It uses intermediate inputs, including read counts, quality-control flags, cell-type labels, ambient-RNA-corrected counts, pseudobulk profiles, Figure 1C embeddings, processed chromatin data, and regulon networks and scores.

## SUPPLEMENTAL INFORMATION

**Document S1.** Figures S1-S7 and Supplemental Note 1

**Table S1.** Studies and endocrine cell populations, related to Figure 1

**Table S2.** Co-detection of serotonin pathway transcripts, related to Figure 1

**Table S3.** Four EC cell markers and the three expression groups, related to Figures 1–3

**Table S4.** Expression correlations and neuronal markers, related to Figure 2

**Table S5.** Differential expression and sensitivity analyses, related to Figure 2

**Table S6.** Intestinal EC cell comparisons across studies, related to Figures 2 and 3

**Table S7.** Overlap with gene lists from other studies, related to Figure 3

**Table S8.** Fetal pancreas and adult brain expression, related to Figures 3 and S4

**Table S9.** Transplantation and extended culture, related to Figure 4

**Table S10.** Regulatory candidates and target enrichment, related to Figure 5

**Table S11.** *CDX2* knockout and wild-type SC-islets, related to Figure 5

**Table S12.** SC-islet samples and experimental design, related to Methods

**Table S13.** Units of analysis and statistical tests, related to Methods

**Table S14.** Other reference genes and selection criteria, related to Methods

**Table S15.** Software, parameters and random seeds, related to Methods

## REFERENCES

Almaça, J., Molina, J., Menegaz, D., Pronin, A.N., Tamayo, A., Slepak, V., Berggren, P.-O., and Caicedo, A. (2016). Human Beta Cells Produce and Release Serotonin to Inhibit Glucagon Secretion from Alpha Cells. Cell Rep. 17, 3281–3291. 10.1016/j.celrep.2016.11.072.

Ashburner, M., Ball, C.A., Blake, J.A., Botstein, D., Butler, H., Cherry, J.M., Davis, A.P., Dolinski, K., Dwight, S.S., Eppig, J.T., et al. (2000). Gene Ontology: tool for the unification of biology. Nat. Genet. 25, 25–29. 10.1038/75556.

Augsornworawat, P., Maxwell, K.G., Velazco-Cruz, L., and Millman, J.R. (2020). Single-Cell Transcriptome Profiling Reveals β Cell Maturation in Stem Cell-Derived Islets after Transplantation. Cell Rep. 32, 108067. 10.1016/j.celrep.2020.108067.

Augsornworawat, P., Hogrebe, N.J., Ishahak, M., Schmidt, M.D., Marquez, E., Maestas, M.M., Veronese-Paniagua, D.A., Gale, S.E., Miller, J.R., Velazco-Cruz, L., et al. (2023). Single-nucleus multi-omics of human stem cell-derived islets identifies deficiencies in lineage specification. Nat. Cell Biol. 25, 904–916. 10.1038/s41556-023-01150-8.

Balboa, D., Barsby, T., Lithovius, V., Saarimäki-Vire, J., Omar-Hmeadi, M., Dyachok, O., Montaser, H., Lund, P.E., Yang, M., Ibrahim, H., et al. (2022). Functional, metabolic and transcriptional maturation of human pancreatic islets derived from stem cells. Nat. Biotechnol. 40, 1042–1055. 10.1038/s41587-022-01219-z.

Bandesh, K., Motakis, E., Nargund, S., Kursawe, R., Selvam, V., Ansarullah, Bhuiyan, R.M., Eryilmaz, G.N., Willett, A.M., White, J.K., et al. (2026). Deep single-cell decoding of human pancreatic islets reveals T2D β-cell gene expression defects. EMBO Journal 45, 3978–4005. 10.1038/s44318-026-00744-w.

Bennet, H., Balhuizen, A., Medina, A., Dekker Nitert, M., Ottosson Laakso, E., Essén, S., Spégel, P., Storm, P., Krus, U., Wierup, N., et al. (2015). Altered serotonin (5-HT) 1D and 2A receptor expression may contribute to defective insulin and glucagon secretion in human type 2 diabetes. Peptides (N.Y.). 71, 113–120. 10.1016/j.peptides.2015.07.008.

Burclaff, J., Bliton, R.J., Breau, K.A., Ok, M.T., Gomez-Martinez, I., Ranek, J.S., Bhatt, A.P., Purvis, J.E., Woosley, J.T., and Magness, S.T. (2022). A Proximal-to-Distal Survey of Healthy Adult Human Small Intestine and Colon Epithelium by Single-Cell Transcriptomics. CMGH 13, 1554–1589. 10.1016/j.jcmgh.2022.02.007.

Chen, Y., Chen, L., Lun, A.T.L., Baldoni, P.L., and Smyth, G.K. (2025). edgeR v4: powerful differential analysis of sequencing data with expanded functionality and improved support for small counts and larger datasets. Nucleic Acids Res. 53, gkaf018. 10.1093/nar/gkaf018.

Côté, F., Thévenot, E., Fligny, C., Fromes, Y., Darmon, M., Ripoche, M.-A., Bayard, E., Hanoun, N., Saurini, F., Lechat, P., et al. (2003). Disruption of the nonneuronal tph1 gene demonstrates the importance of peripheral serotonin in cardiac function. Proceedings of the National Academy of Sciences 100, 13525–13530. 10.1073/pnas.2233056100.

Du, Y., Liang, Z., Wang, S., Sun, D., Wang, X., Liew, S.Y., Lu, S., Wu, S., Jiang, Y., Wang, Y., et al. (2022). Human pluripotent stem-cell-derived islets ameliorate diabetes in non-human primates. Nat. Med. 28, 272–282. 10.1038/s41591-021-01645-7.

Egozi, A., Llivichuzhca-Loja, D., McCourt, B.T., Bahar Halpern, K., Farack, L., An, X., Wang, F., Chen, K., Konnikova, L., and Itzkovitz, S. (2021). Insulin is expressed by enteroendocrine cells during human fetal development. Nat. Med. 27, 2104–2107. 10.1038/s41591-021-01586-1.

Ekholm, R., Ericson, L.E., and Lundquist, I. (1971). Monoamines in the pancreatic islets of the mouse. Diabetologia 7, 339–348. 10.1007/BF01219468.

Elmentaite, R., Ross, A.D.B., Roberts, K., James, K.R., Ortmann, D., Gomes, T., Nayak, K., Tuck, L., Pritchard, S., Bayraktar, O.A., et al. (2020). Single-Cell Sequencing of Developing Human Gut Reveals Transcriptional Links to Childhood Crohn’s Disease. Dev. Cell 55, 771–783.e5. 10.1016/j.devcel.2020.11.010.

Elmentaite, R., Kumasaka, N., Roberts, K., Fleming, A., Dann, E., King, H.W., Kleshchevnikov, V., Dabrowska, M., Pritchard, S., Bolt, L., et al. (2021). Cells of the human intestinal tract mapped across space and time. Nature 597, 250–255. 10.1038/s41586-021-03852-1.

Fasolino, M., Schwartz, G.W., Patil, A.R., Mongia, A., Golson, M.L., Wang, Y.J., Morgan, A., Liu, C., Schug, J., Liu, J., et al. (2022). Single-cell multi-omics analysis of human pancreatic islets reveals novel cellular states in type 1 diabetes. Nat. Metab. 4, 284–299. 10.1038/s42255-022-00531-x.

Fiancette, R.B., Huang, J., Stephens, C., Hibbert, J.E., Hewitt, G., Carlein, C., Shilleh, A.H., Clinton, C., De Abreu Queiros Osorio, L., Tourigny, D.S., et al. (2026). High-purity stem cell-derived β-cells recapitulate key transcriptional and functional features of human islets. bioRxiv, 10.64898/2026.05.22.726825.

Gross, S., Garofalo, D.C., Balderes, D.A., Mastracci, T.L., Dias, J.M., Perlmann, T., Ericson, J., and Sussel, L. (2016). The novel enterochromaffin marker Lmx1a regulates serotonin biosynthesis in enteroendocrine cell lineages downstream of Nkx2.2. Development (Cambridge) 143, 2616–2628. 10.1242/dev.130682.

Hao, Y., Stuart, T., Kowalski, M.H., Choudhary, S., Hoffman, P., Hartman, A., Srivastava, A., Molla, G., Madad, S., Fernandez-Granda, C., et al. (2024). Dictionary learning for integrative, multimodal and scalable single-cell analysis. Nat. Biotechnol. 42, 293–304. 10.1038/s41587-023-01767-y.

Hickey, J.W., Becker, W.R., Nevins, S.A., Horning, A., Perez, A.E., Zhu, C., Zhu, B., Wei, B., Chiu, R., Chen, D.C., et al. (2023). Organization of the human intestine at single-cell resolution. Nature 619, 572–584. 10.1038/s41586-023-05915-x.

Hogrebe, N.J., Schmidt, M.D., Augsornworawat, P., Gale, S.E., Shunkarova, M., and Millman, J.R. (2026). Depolymerizing F-actin accelerates the exit from pluripotency to enhance stem cell-derived islet differentiation. Nature Communications 17, 4781. 10.1038/s41467-026-71324-z.

Holloway, E.M., Czerwinski, M., Tsai, Y.-H., Wu, J.H., Wu, A., Childs, C.J., Walton, K.D., Sweet, C.W., Yu, Q., Glass, I., et al. (2021). Mapping Development of the Human Intestinal Niche at Single-Cell Resolution. Cell Stem Cell 28, 568–580.e4. 10.1016/j.stem.2020.11.008.

Hung, Y.-H., Huang, S., Dame, M.K., Yu, Q., Yu, Q.C., Zeng, Y.A., Camp, J.G., Spence, J.R., and Sethupathy, P. (2021). Chromatin regulatory dynamics of early human small intestinal development using a directed differentiation model. Nucleic Acids Res. 49, 726–744. 10.1093/nar/gkaa1204.

Jaim-Etcheverry, G., and Zieher, L.M. (1968). Electron Microscopic Cytochemistry of 5-Hydroxytryptamine (5-HT) in the Beta Cells of Guinea Pig Endocrine Pancreas. Endocrinology 83, 917–923. 10.1210/endo-83-5-917.

Jing, C., Sterr, M., Caliskan, Ö.S., Saber, L., Rogers, N.K., Ogden, S., Kozawa, K., Karampelias, C., Jaki, J., Bastidas-Ponce, A., et al. (2026). Charting Endocrine Progenitors Across Species and Organs. Advanced Science 13, e22011. 10.1002/advs.202522011.

Kaestner, K.H., Powers, A.C., Naji, A., and Atkinson, M.A. (2019). NIH Initiative to Improve Understanding of the Pancreas, Islet, and Autoimmunity in Type 1 Diabetes: The Human Pancreas Analysis Program (HPAP). Diabetes 68, 1394–1402. 10.2337/db19-0058.

Liberzon, A., Birger, C., Thorvaldsdóttir, H., Ghandi, M., Mesirov, J.P., and Tamayo, P. (2015). The Molecular Signatures Database Hallmark Gene Set Collection. Cell Syst. 1, 417–425. 10.1016/j.cels.2015.12.004.

Liu, D., Song, B., Li, Z., Zhang, S., Fabiha, T., Zhao, J., Inoki, A., Piccand, J., Soh, C.-L., Dixon, G., et al. (2025). A stem cell knockout village reveals lineage rewiring and a non-canonical islet cell fate in monogenic diabetes. bioRxiv, 10.64898/2025.12.23.696311.

Mawe, G.M., and Hoffman, J.M. (2013). Serotonin signalling in the gut-functions, dysfunctions and therapeutic targets. Nat. Rev. Gastroenterol. Hepatol. 10, 473–486. 10.1038/nrgastro.2013.105.

Maxwell, K.G., Augsornworawat, P., Velazco-Cruz, L., Kim, M.H., Asada, R., Hogrebe, N.J., Morikawa, S., Urano, F., and Millman, J.R. (2020). Gene-edited human stem cell–derived β cells from a patient with monogenic diabetes reverse preexisting diabetes in mice. Sci. Transl. Med. 12, eaax9106. 10.1126/scitranslmed.aax9106.

McCauley, H.A., Riedman, A.M., Enriquez, J.R., Zhang, X., Watanabe-Chailland, M., Sanchez, J.G., Kechele, D.O., Paul, E.F., Riley, K., Burger, C., et al. (2023). Enteroendocrine Cells Protect the Stem Cell Niche by Regulating Crypt Metabolism in Response to Nutrients. CMGH 15, 1293–1310. 10.1016/j.jcmgh.2022.12.016.

Milacic, M., Beavers, D., Conley, P., Gong, C., Gillespie, M., Griss, J., Haw, R., Jassal, B., Matthews, L., May, B., et al. (2024). The Reactome Pathway Knowledgebase 2024. Nucleic Acids Res. 52, D672–D678. 10.1093/nar/gkad1025.

Misra, P.S., McGaugh, E.C., Huang, H., Cho, A., Lin, J., Sarangi, F., Oakie, A., Sambathkumar, R., Song, Y., Fabríciová, V., et al. (2026). Efficient control of enterochromaffin versus islet differentiation from human pluripotent stem cell-derived pancreatic progenitors. Nature Communications 17, 4137. 10.1038/s41467-026-70666-y.

Ohta, Y., Kosaka, Y., Kishimoto, N., Wang, J., Smith, S.B., Honig, G., Kim, H., Gasa, R.M., Neubauer, N., Liou, A., et al. (2011). Convergence of the Insulin and Serotonin Programs in the Pancreatic β-Cell. Diabetes 60, 3208–3216. 10.2337/db10-1192.

Olaniru, O.E., Kadolsky, U., Kannambath, S., Vaikkinen, H., Fung, K., Dhami, P., and Persaud, S.J. (2023). Single-cell transcriptomic and spatial landscapes of the developing human pancreas. Cell Metab. 35, 184–199.e5. 10.1016/j.cmet.2022.11.009.

Reichman, T.W., Markmann, J.F., Odorico, J., Witkowski, P., Fung, J.J., Wijkstrom, M., Kandeel, F., de Koning, E.J.P., Peters, A.L., Mathieu, C., et al. (2025). Stem Cell–Derived, Fully Differentiated Islets for Type 1 Diabetes. New England Journal of Medicine 393, 858–868. 10.1056/nejmoa2506549.

Ritchie, M.E., Phipson, B., Wu, D., Hu, Y., Law, C.W., Shi, W., and Smyth, G.K. (2015). Limma powers differential expression analyses for RNA-sequencing and microarray studies. Nucleic Acids Res. 43, e47. 10.1093/nar/gkv007.

Sanchez-Castro, E.E., Ishahak, M., Le, T., Maestas, M.M., Hernandez-Rincon, D.C., Mukherjee, N., Bradley, K., Lu, J., Gale, S.E., and Millman, J.R. (2026). Predictive control of human pancreatic cell fate using a digital model of in vitro differentiation. bioRxiv, 10.64898/2026.04.27.721124.

Schmidt, M.D., Ishahak, M., Augsornworawat, P., and Millman, J.R. (2024). Comparative and integrative single cell analysis reveals new insights into the transcriptional immaturity of stem cell-derived β cells. BMC Genomics 25, 105. 10.1186/s12864-024-10013-x.

Siehler, J., Bilekova, S., Chapouton, P., Dema, A., Albanese, P., Tamara, S., Jain, C., Sterr, M., Enos, S.J., Chen, C., et al. (2024). Inceptor binds to and directs insulin towards lysosomal degradation in β cells. Nat. Metab. 6, 2374–2390. 10.1038/s42255-024-01164-y.

Siletti, K., Hodge, R., Mossi Albiach, A., Lee, K.W., Ding, S.L., Hu, L., Lönnerberg, P., Bakken, T., Casper, T., Clark, M., et al. (2023). Transcriptomic diversity of cell types across the adult human brain. Science 382, eadd7046. 10.1126/SCIENCE.ADD7046.

Sinagoga, K.L., McCauley, H.A., Múnera, J.O., Reynolds, N.A., Enriquez, J.R., Watson, C., Yang, H.C., Helmrath, M.A., and Wells, J.M. (2018). Deriving functional human enteroendocrine cells from pluripotent stem cells. Development (Cambridge) 145, dev165795. 10.1242/dev.165795.

Singh, A., Poling, H.M., Chaturvedi, P., Thorner, K., Sundaram, N., Kechele, D.O., Childs, C.J., McCauley, H.A., Fisher, G.W., Brown, N.E., et al. (2023). Transplanted human intestinal organoids: a resource for modeling human intestinal development. Development (Cambridge) 150, dev201416. 10.1242/dev.201416.

Sjölund, K., Sandén, G., Håkanson, R., and Sundler, F. (1983). Endocrine Cells in Human Intestine: An Immunocytochemical Study. Gastroenterology 85, 1120–1130. 10.1016/S0016-5085(83)80080-8.

Subramanian, A., Tamayo, P., Mootha, V.K., Mukherjee, S., Ebert, B.L., Gillette, M.A., Paulovich, A., Pomeroy, S.L., Golub, T.R., Lander, E.S., et al. (2005). Gene set enrichment analysis: A knowledge-based approach for interpreting genome-wide expression profiles. Proceedings of the National Academy of Sciences 102, 15545–15550. 10.1073/pnas.0506580102.

Van de Sande, B., Flerin, C., Davie, K., De Waegeneer, M., Hulselmans, G., Aibar, S., Seurinck, R., Saelens, W., Cannoodt, R., Rouchon, Q., et al. (2020). A scalable SCENIC workflow for single-cell gene regulatory network analysis. Nat. Protoc. 15, 2247–2276. 10.1038/s41596-020-0336-2.

Veres, A., Faust, A.L., Bushnell, H.L., Engquist, E.N., Kenty, J.H.R., Harb, G., Poh, Y.C., Sintov, E., Gürtler, M., Pagliuca, F.W., et al. (2019). Charting cellular identity during human in vitro β-cell differentiation. Nature 569, 368–373. 10.1038/s41586-019-1168-5.

Wang, Y., Song, W., Wang, J., Wang, T., Xiong, X., Qi, Z., Fu, W., Yang, X., and Chen, Y.-G. (2020). Single-cell transcriptome analysis reveals differential nutrient absorption functions in human intestine. Journal of Experimental Medicine 217, e20191130. 10.1084/jem.20191130.

Weng, C., Xi, J., Li, H., Cui, J., Gu, A., Lai, S., Leskov, K., Ke, L., Jin, F., and Li, Y. (2020). Single-cell lineage analysis reveals extensive multimodal transcriptional control during directed beta-cell differentiation. Nat. Metab. 2, 1443–1458. 10.1038/s42255-020-00314-2.

Wolf, F.A., Angerer, P., and Theis, F.J. (2018). SCANPY: Large-scale single-cell gene expression data analysis. Genome Biol. 19, 15. 10.1186/s13059-017-1382-0.

Wu, S., Chandel, S., Bryzgalova, G., Efstathopoulos, P., Blust, K., Zhao, C., Erbil, E., Falk, A., Hedhammar, M., Berggren, P.O., et al. (2026). An optimized protocol for efficient derivation of pancreatic islets from multiple human pluripotent stem cell lines. Stem Cell Reports 21, 102892. 10.1016/j.stemcr.2026.102892.

Wu, T., Hu, E., Xu, S., Chen, M., Guo, P., Dai, Z., Feng, T., Zhou, L., Tang, W., Zhan, L., et al. (2021). clusterProfiler 4.0: A universal enrichment tool for interpreting omics data. Innovation 2, 100141. 10.1016/j.xinn.2021.100141.

Young, M.D., and Behjati, S. (2020). SoupX removes ambient RNA contamination from droplet-based single-cell RNA sequencing data. Gigascience 9, giaa151. 10.1093/gigascience/giaa151.

Yu, Q., Kilik, U., Holloway, E.M., Tsai, Y.H., Harmel, C., Wu, A., Wu, J.H., Czerwinski, M., Childs, C.J., He, Z., et al. (2021a). Charting human development using a multi-endodermal organ atlas and organoid models. Cell 184, 3281–3298.e22. 10.1016/j.cell.2021.04.028.

Yu, X.-X., Qiu, W.-L., Yang, L., Wang, Y.-C., He, M.-Y., Wang, D., Zhang, Y., Li, L.-C., Zhang, J., Wang, Y., et al. (2021b). Sequential progenitor states mark the generation of pancreatic endocrine lineages in mice and humans. Cell Res. 31, 886–903. 10.1038/s41422-021-00486-w.

Zhu, H., Wang, G., Nguyen-Ngoc, K.V., Kim, D., Miller, M., Goss, G., Kovsky, J., Harrington, A.R., Saunders, D.C., Hopkirk, A.L., et al. (2023). Understanding cell fate acquisition in stem-cell-derived pancreatic islets using single-cell multiome-inferred regulomes. Dev. Cell 58, 727–743.e11. 10.1016/j.devcel.2023.03.011.

