## Supplemental Figures 1-7 for "Serotonergic Cells in Stem Cell-Derived Islets Are Transcriptionally Distinct from Intestinal Enterochromaffin Cells"

Document S1. Figures S1-S7 and Supplemental Note 1

Studies are named in the figure legends by first author and year (Augsornworawat et al., 2020, 2023; Balboa et al., 2022; Bandesh et al., 2026; Du et al., 2022; Egozi et al., 2021; Elmentaite et al., 2020, 2021; Fasolino et al., 2022; Hickey et al., 2023; Maxwell et al., 2020; McCauley et al., 2023; Siehler et al., 2024; Yu et al., 2021b; Zhu et al., 2023).

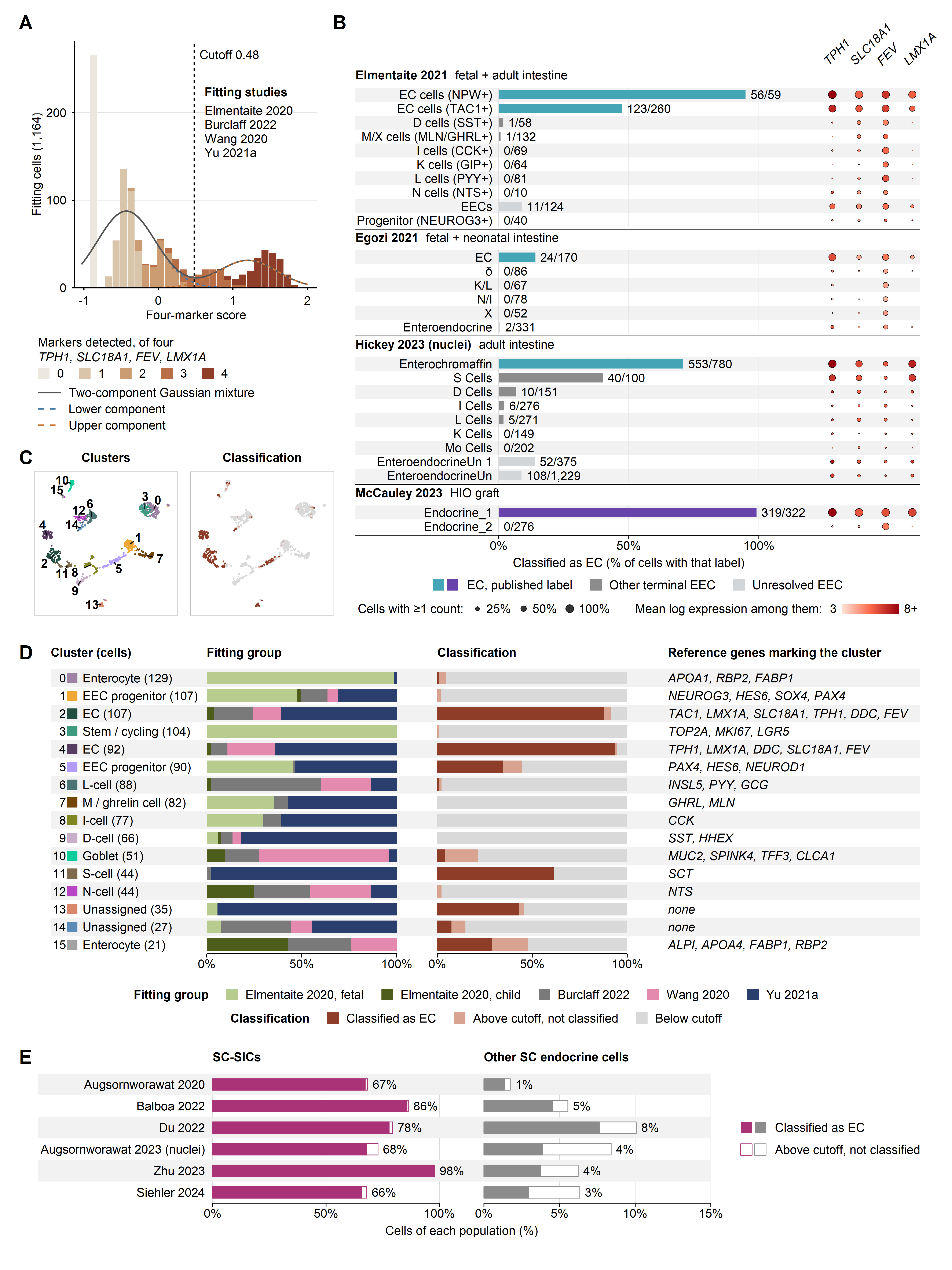

**Figure S1. Fitting and evaluation of the four-marker EC classifier.**

**(A)** Four-marker scores for the 1,164 enteroendocrine cells (EECs) used to fit the enterochromaffin (EC) classifier. Each score is the mean standardized ln(1 + CPM) expression of *TPH1*, *SLC18A1*, *FEV* and *LMX1A*. Bar colors indicate the number of markers detected. The dashed line marks the cutoff from a two-component Gaussian mixture fitted without EC-specific labels (0.482, shown as 0.48).

**(B)** Percentage of cells classified as EC within each published cell-type label in four held-out datasets. Numbers beside the bars give the number classified as EC and the total for that label. Unresolved EECs have no published subtype. For each marker, dot area indicates the percentage of cells with at least one count in the uncorrected matrix. Color indicates mean ln(1 + CPM) expression among cells with a detectable count, on a scale from 3 to 8.

**(C)** Integrated embedding of the fitting cells in A, colored by cluster (left) or EC classification (right). Cluster numbers and colors correspond to D. The four classifier genes were excluded from the embedding and clustering.

**(D)** Composition of each cluster by fitting group and EC classification. We assigned cluster identities using the reference genes listed at right. The EC reference genes include all four classifier markers. Unassigned clusters had no reference-gene designation.

**(E)** EC classification in SC-SICs and other SC endocrine cells (SC-α, SC-β, SC-δ, SC-ε and SC-γ) from six studies. Filled bars and percentages show the fraction classified as EC. Classification required a score at or above the cutoff in A, detection of at least two markers and neighborhood support. Outlined segments show cells that reached the cutoff but did not meet all three criteria. The two plots have different horizontal scales.

CPM, counts per million. See also Figure 1E and Tables S1 and S3.

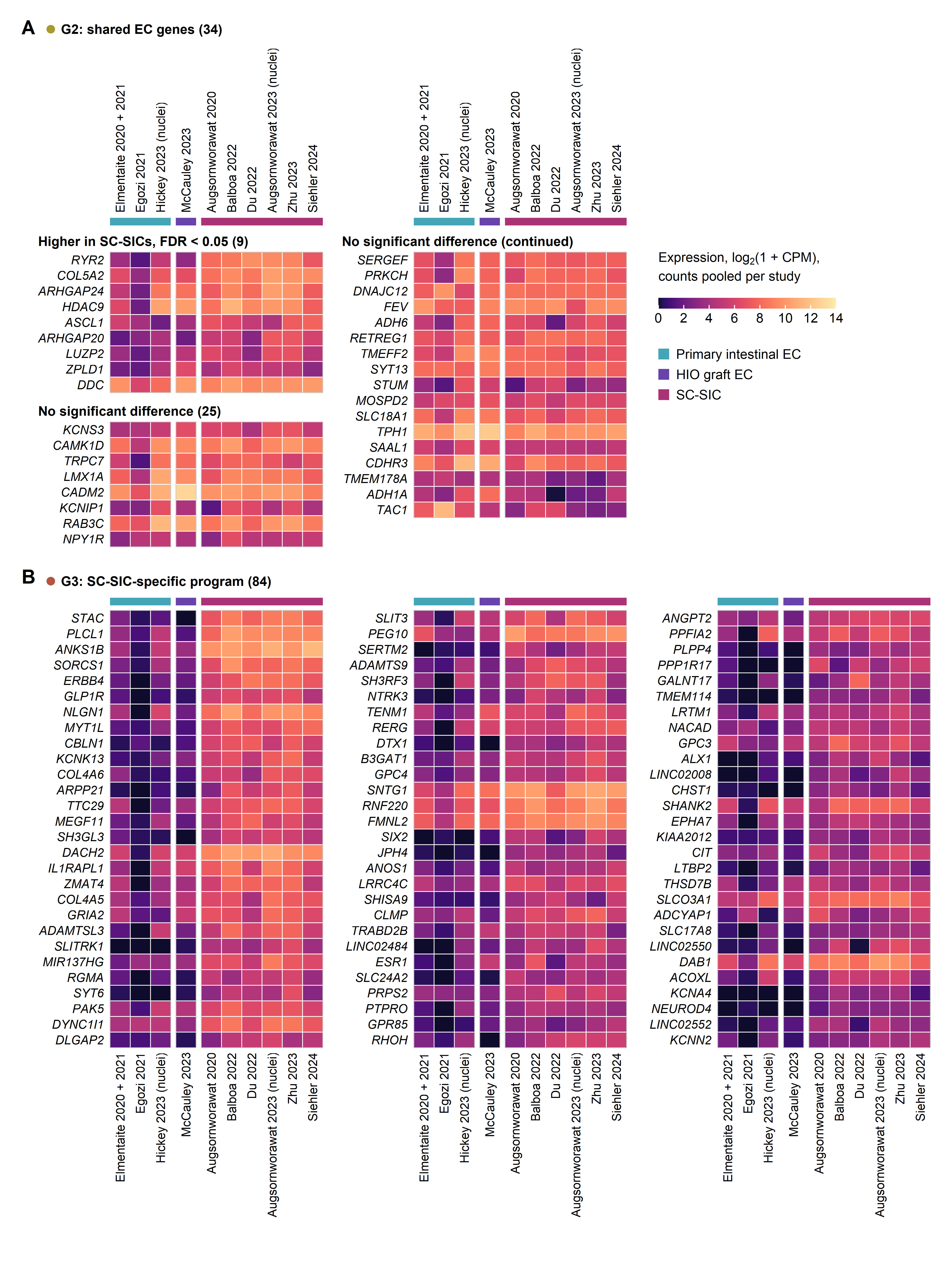

**Figure S2. Expression of G2 and G3 genes across intestinal EC cells, HIO graft EC cells and SC-SICs.**

**(A)** Expression of the 34 shared EC genes (G2). The first block shows the nine genes with significantly higher expression in SC-SICs than in intestinal EC cells in Figure 2C. The remaining 25 showed no significant difference. Within each block, genes are ordered by decreasing log2 fold change (SC-SICs minus intestinal EC cells).

**(B)** All 84 genes in the SC-SIC-specific program (G3), ordered down successive blocks by decreasing absolute moderated t statistic in Figure 2C. Figure 3C shows the 28 genes with the largest expression differences, ordered by that difference.

In A and B, counts were pooled within each study and cell population and transformed to log2(1 + CPM) using the same color scale as in Figures 3B and 3C. HIO graft EC cells were excluded from gene-group selection.

The primary intestinal EC columns show Elmentaite 2020 + 2021 (18 samples, 364 cells), Egozi 2021 (6 samples, 170 cells) and Hickey 2023 (9 samples, 780 nuclei). The HIO graft EC column shows McCauley 2023 (3 samples, 322 cells). The SC-SIC columns show Augsornworawat 2020 (1 sample, 858 cells), Balboa 2022 (3 samples, 843 cells), Du 2022 (1 sample, 401 cells), Augsornworawat 2023 (3 samples, 13,456 nuclei), Zhu 2023 (1 sample, 1,081 cells) and Siehler 2024 (1 sample, 770 cells).

The two Zhu 2023 time points were pooled here and in Figure 2B (10 SC-islet samples) and counted separately in Figure 2C (11 samples). CPM, counts per million. See also Tables S3, S5 and S6.

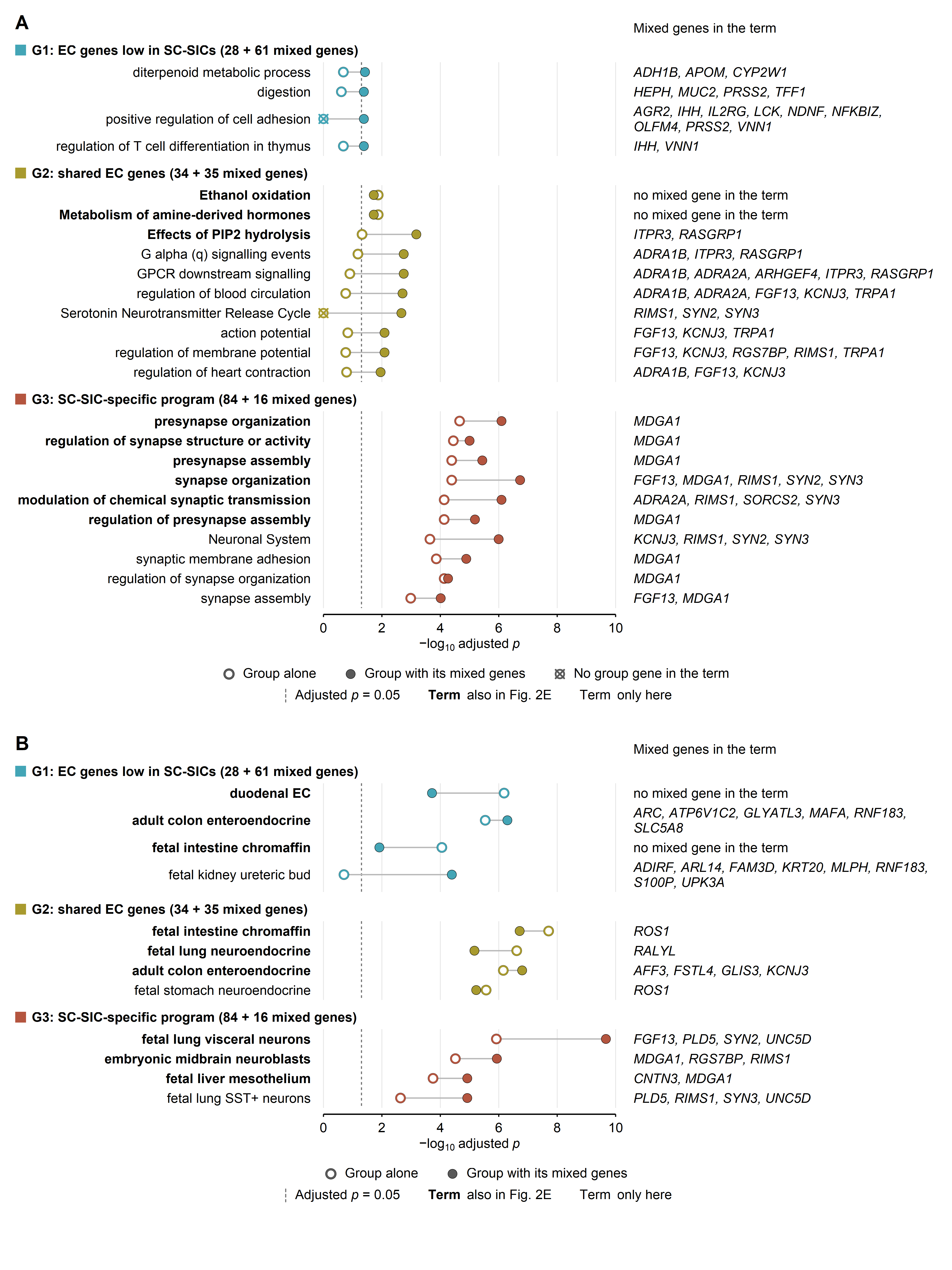

**Figure S3. Sensitivity of gene-group enrichment to the inclusion of mixed genes.**

**(A)** Pathway terms from Gene Ontology Biological Process and Reactome. No Hallmark gene sets were significantly enriched.

**(B)** Cell-type signatures from the Molecular Signatures Database (MSigDB C8).

Mixed genes showed at least twofold enrichment in intestinal EC cells relative to other EECs in two of three studies. We added 61 mixed genes that otherwise met the G1 criteria to G1 (89 genes in total) and 35 that otherwise met the G2 criteria to G2 (69 genes). We also added to G3 the 16 of these 35 genes with significantly higher expression in SC-SICs than in intestinal EC cells (Figure 2C). The expanded G3 group contains 100 genes and shares 16 with expanded G2.

We tested enrichment against the 14,974 genes tested in Figure 2C using one-sided hypergeometric tests with Benjamini-Hochberg correction within each gene group and collection. Open and filled circles show −log10 of the adjusted p value for the original and expanded groups, respectively. Colors identify G1 (teal), G2 (gold) and G3 (red). A crossed circle marks a term with no gene from the original group. The dashed line marks adjusted p = 0.05.

Bold terms also appear in Figure 2E. We selected additional terms by the lowest adjusted p values in the original or expanded groups, excluding terms with identical gene membership and, in B, additional signatures from the same study and tissue. The right column lists the mixed genes in each term. Changes in group size and multiple-testing correction can affect adjusted p values even for terms containing no mixed genes. See also Tables S3 and S14.

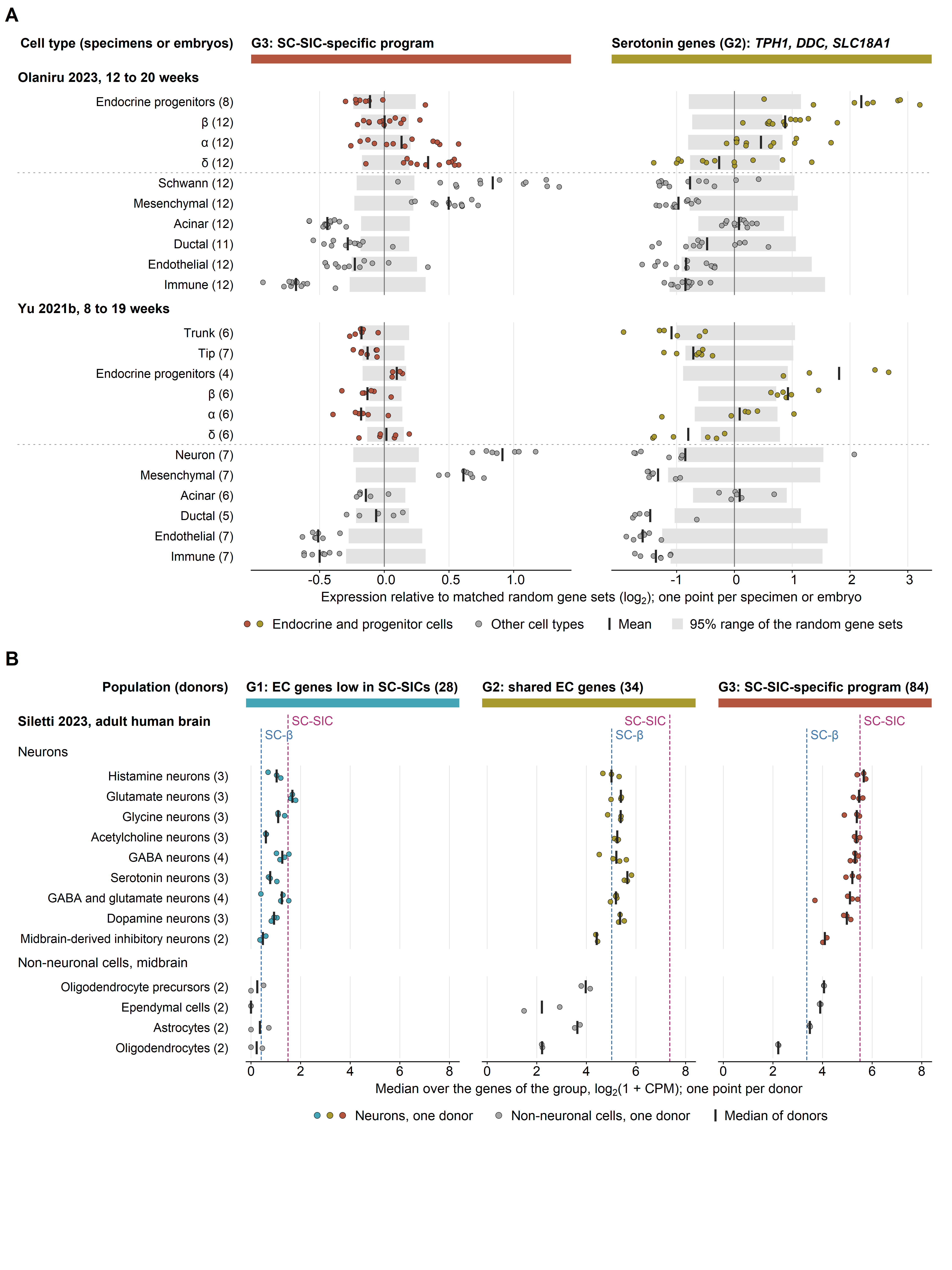

**Figure S4. Serotonin pathway genes and G3 in fetal pancreas, and gene-group expression in adult human brain.**

**(A)** Human fetal pancreas profiles from two studies outside the 15-study cohort. Each point represents at least 10 cells of one published cell type from one specimen (Olaniru et al., 2023) or embryo (Yu 2021b, one per age). Olaniru 2023 specimens span 12-20 weeks post-conception. Yu 2021b reported ages of 8-19 weeks, estimated from the last menstrual period and crown-rump length. We pooled the four Yu endocrine progenitor clusters and omitted PP, ε, α/PP progenitor and polyhormonal cells.

For each profile, we calculated mean log2(1 + CPM) expression across the 74 G3 genes matched by symbol in both datasets or across three serotonin pathway genes (*TPH1*, *DDC* and *SLC18A1*). We subtracted the average of the corresponding means for 500 random gene sets matched for size and expression. Colored points indicate endocrine and progenitor cells and grey points indicate other cell types. Black ticks mark the mean across specimens or embryos in each row. Grey bars span the 2.5th to 97.5th percentiles of the centered row means for the 500 random sets. Compare the black tick with the grey bar in the same row.

**(B)** Adult human brain (Siletti et al., 2023). Each point shows median log2(1 + CPM) expression across the genes in one group after pooling counts for one donor and population. Populations required at least two donors with at least 30 nuclei each. Black ticks mark medians across donors. Dashed lines mark the SC-SIC and SC-β medians from Figure 3A. Parentheses give donor counts after population names and gene counts after group names.

We grouped neuronal clusters from the Splatter supercluster by annotated neurotransmitter. The GABA and glutamate row includes clusters annotated with both transmitters. Serotonergic and dopaminergic neurons are the individual clusters shown in Figure 3A. The GABA row includes the thalamic GABA neurons from Figure 3A. Midbrain-derived inhibitory neurons and non-neuronal cells come from a single dissection of the periaqueductal grey and dorsal raphe.

Most nuclei in the Splatter supercluster came from the midbrain, hypothalamus, pons, medulla and thalamus. The analysis omitted the cortical, hippocampal, striatal and cerebellar superclusters, although dissections from these regions contributed some nuclei to the Splatter supercluster. CPM, counts per million. See also Table S8.

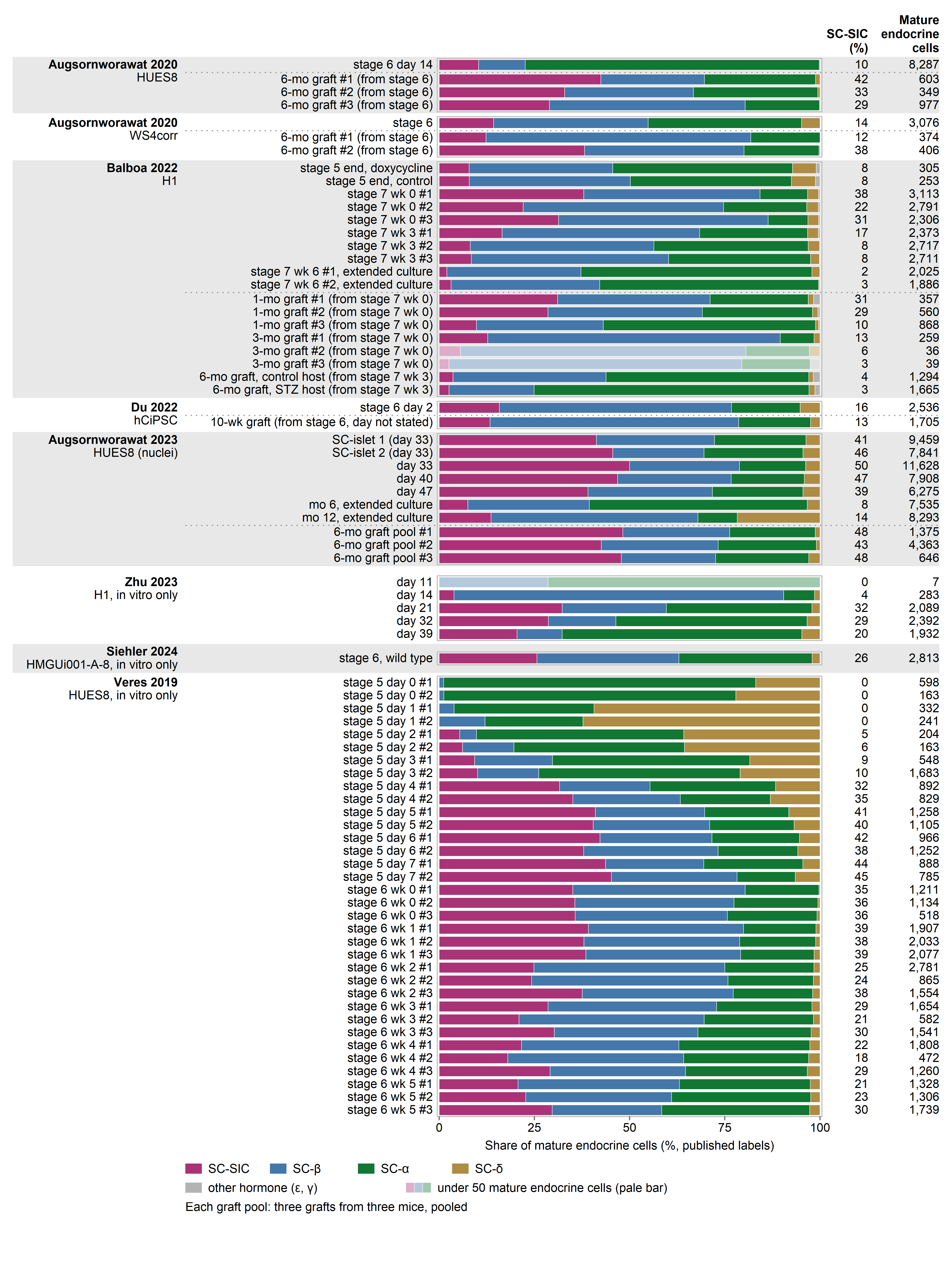

**Figure S5. Mature endocrine composition of 77 SC-islet samples and grafts.**

Each row represents one sequenced sample. Bars show the proportions of SC-SICs (magenta), SC-β (blue), SC-α (green), SC-δ (gold) and other hormone-positive cells (ε and γ, grey) among mature endocrine cells. The denominator excludes progenitor, polyhormonal, cycling, off-target and nonendocrine cells. Pale bars mark samples with fewer than 50 mature endocrine cells. The columns at right give the SC-SIC percentage and mature endocrine cell count.

Dotted lines separate in vitro samples (above) from grafts (below) within each study. The Maxwell 2020 WS4corr stage 6 sample appears alongside the Augsornworawat 2020 WS4corr grafts. Numbers after # distinguish samples sequenced separately at the same time point. These samples may come from the same differentiation. Veres 2019 samples represent separate differentiations. Zhu 2023 time points come from one differentiation. “Extended culture” identifies endpoints in Figure 4B.

The three Balboa 2022 graft samples at 3 months appear separately here and were pooled into one endpoint in Figures 4A, 4B, S6A and S6B. Each of the three Augsornworawat 2023 graft pools at 6 months combines three grafts from three mice.

“Nuclei” denotes single-nucleus RNA sequencing. hCiPSC, human chemically induced pluripotent stem cell. STZ, streptozotocin. wk, week. mo, month. See also Tables S9, S12 and S13.

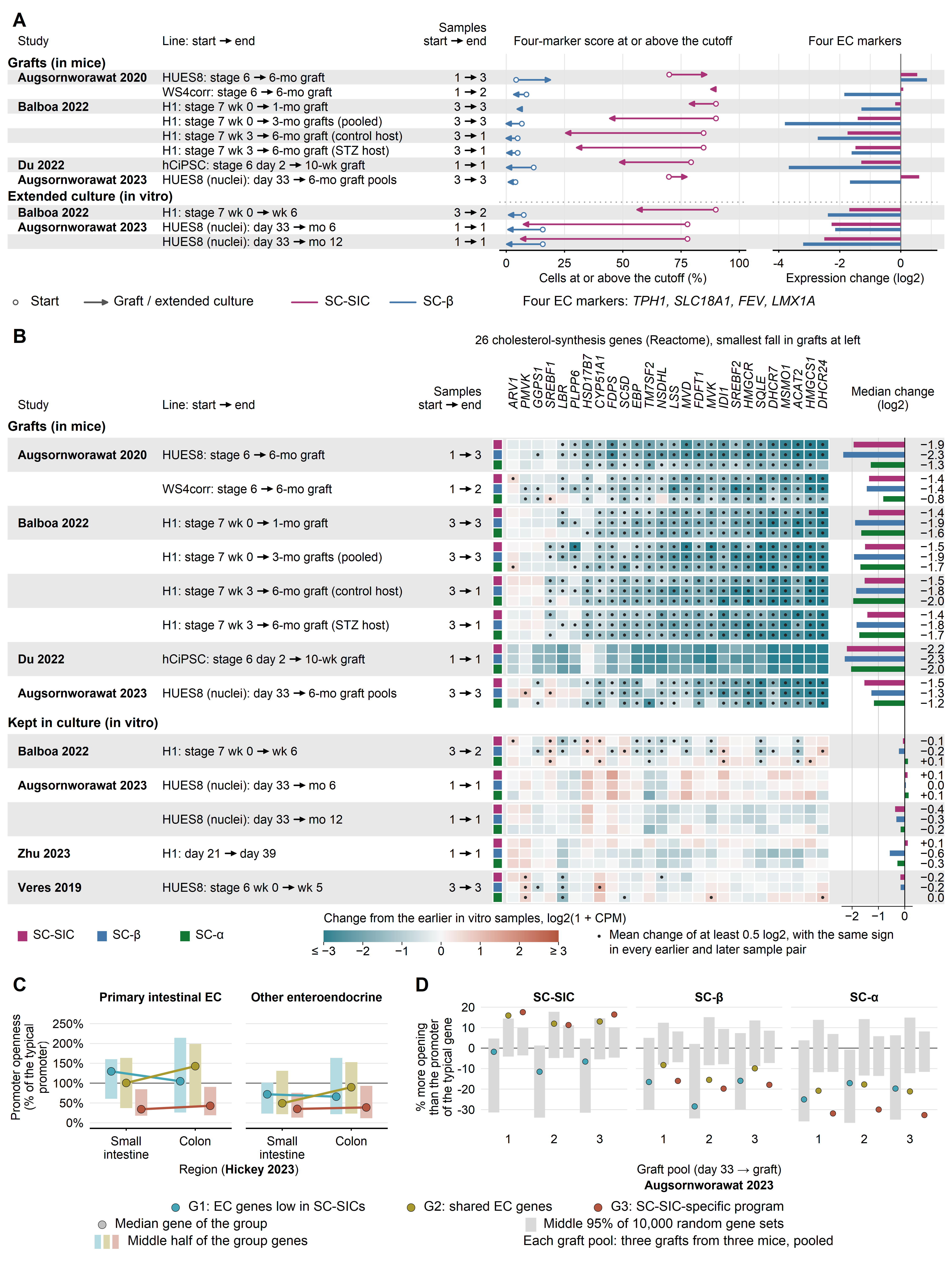

**Figure S6. EC marker scores and cholesterol-synthesis gene expression after transplantation or culture, and promoter accessibility in intestine and SC-islets.**

**(A)** Left, percentage of SC-SICs and SC-β cells at or above the four-marker score cutoff, weighting samples equally. The marker-count and neighborhood-support criteria required for full EC classification were not applied, although every plotted cell at or above the cutoff had at least two detected markers. Open circles indicate baseline samples and arrowheads indicate graft or extended-culture endpoints. Graft baselines are those in Figure 4A; extended-culture baselines are stage 7 week 0 (Balboa et al., 2022) and stage 6 week 2 (day 33; Augsornworawat et al., 2023). Right, baseline-to-endpoint change in pseudobulk log2(1 + CPM) expression averaged across the four EC markers. Arrowheads alone indicate changes too small to display an arrow.

**(B)** Each tile shows the difference in mean log2(1 + CPM) expression of one cholesterol-synthesis gene between later samples (grafts or later culture samples) and baseline in vitro samples within a cell type. Baselines are as in A; the two additional culture comparisons start at day 21 (Zhu et al., 2023) and stage 6 week 0 (Veres et al., 2019). Dots indicate genes with an absolute mean expression change ≥ 0.5 and the same direction of change in every pairing of one baseline and one endpoint sample, requiring at least two pairs. Dots are omitted for 1 → 1 comparisons and do not indicate statistical significance. Bars and values indicate median expression changes across the 26 measured genes of the Reactome Cholesterol Biosynthesis pathway.

**(C)** Relative promoter accessibility in primary intestinal EC and other enteroendocrine cells from Hickey 2023, normalized to the median across genes with promoter peaks within the same cell type and profile (100%; Figure 4C), pooling six donors (EC: 267 small-intestine and 137 colon nuclei; other enteroendocrine: 444 and 100, respectively).

**(D)** Changes in promoter accessibility from the mean of three in vitro baseline samples to each of the three Augsornworawat 2023 6-month graft pools. As in Figure 4D, the difference (d) between the median gene-group change and the median change across all measured genes on the log2(1 + CPM) scale is expressed as 100 × (2^d − 1). Observed changes were compared with those of 10,000 random gene sets matched for size and baseline accessibility within each cell type; grey bars indicate the 2.5th to 97.5th percentiles of the random-set changes. Two-sided empirical p values were not corrected for multiple testing and are not plotted.

In A and B, the Balboa 2022 3-month row pools three graft samples into one endpoint.

CPM, counts per million. “Nuclei” denotes single-nucleus RNA sequencing. hCiPSC, human chemically induced pluripotent stem cell. STZ, streptozotocin. wk, week. mo, month. See also Figure 4 and Tables S9, S12 and S13.

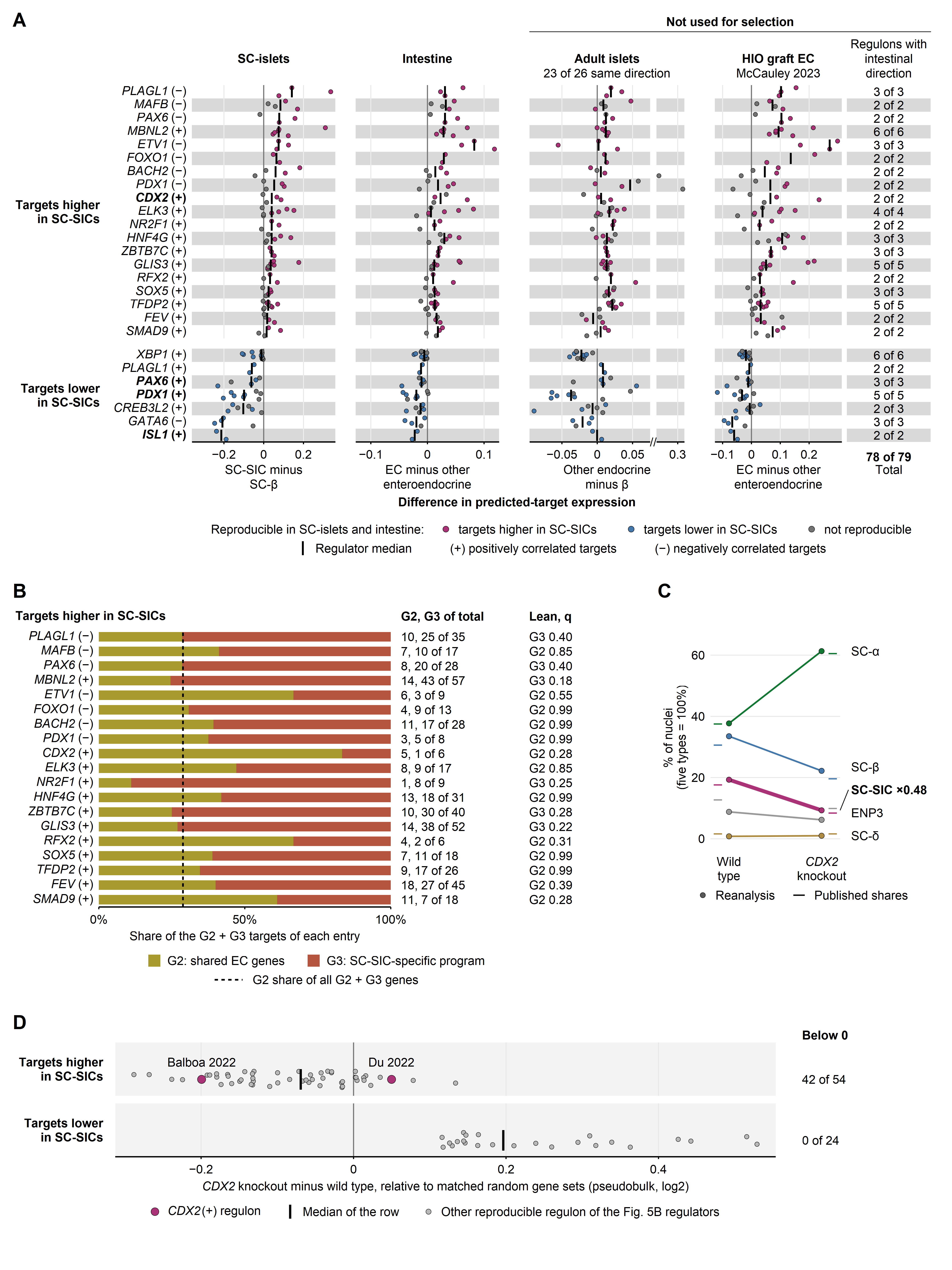

**Figure S7. Regulon reproducibility, target enrichment and transcriptional changes associated with *CDX2* knockout.**

**(A)** Each row corresponds to one of the 26 entries for 23 transcription factors in Figure 5B. The signs (+) and (−) indicate positive and negative correlations between factor and target expression during network inference. Points represent individual regulons. Ticks mark medians across all regulons in a row, including those that did not meet the reproducibility criteria (grey). Bold labels mark the (+) entries for *CDX2*, *ISL1*, *PAX6* and *PDX1*.

The first three columns show the AUCell target score differences in Figure 5B. We compared SC-SICs with SC-β cells, intestinal EC cells with other EECs and other adult islet endocrine cells with adult β cells, subtracting the second population from the first. The fourth column compares HIO graft EC cells (Endocrine_1) with Endocrine_2 cells in McCauley 2023. The columns have different scales. The adult islet axis breaks at 0.075.

Of 122 regulons, 79 met the reproducibility criteria. Magenta and blue indicate higher and lower target scores in SC-SICs than in SC-β cells, respectively. After excluding the study used to infer each network, differences had to agree in direction across all eligible SC-islet studies (at least five, each with matched p < 0.05) and all eligible intestinal studies. Selection used only these two comparisons. “Same direction” counts entries with matching adult and SC-islet median signs. The right column counts reproducible regulons with matching HIO and intestinal signs.

**(B)** G2 and G3 targets pooled across reproducible regulons for each of the 19 entries with higher target scores in SC-SICs. The dashed line marks the G2 share of all G2 and G3 genes (34 of 118). “Lean” identifies the group with a larger share of targets than expected from group size alone. The corresponding q value gives the adjusted p value for that group. None of the 19 comparisons shown met the q < 0.05 threshold. One-sided exact tests combined hypergeometric probabilities across expression bins, conditioning on group size within each bin. Benjamini-Hochberg correction covered all 50 tests described in Methods.

**(C)** Proportions of five populations among day-21 nuclei from one wild-type and one *CDX2* knockout-clone library (Zhu 2023). The denominator comprises SC-SICs, SC-α, SC-β, SC-δ and ENP3 cells (*RFX3*+ late endocrine progenitors). Unassigned, PP1, PP2 and ENP1 nuclei were excluded. Points show proportions after label transfer from the all-stage reference. Dashes show published proportions, also based on transferred labels. The SC-SIC proportion in the knockout was 0.48 times the wild-type proportion.

**(D)** Target expression in SC-SICs from the two libraries in C. For each regulon, we averaged the knockout-minus-wild-type difference in pseudobulk log2(1 + CPM) across targets and subtracted the median difference for 500 expression-matched random gene sets. Points represent the 78 of 79 reproducible regulons with at least five targets detected in at least 5% of SC-SIC nuclei. Magenta points identify the two *CDX2* (+) regulons by source network. Ticks mark row medians. Counts at right give the number of regulons below zero. Regulons can share targets, so their effects are not independent. The random sets provide a reference within these two libraries. They cannot establish biological reproducibility.

CPM, counts per million. See also Tables S10 and S11.

### SUPPLEMENTAL NOTE 1. DEVELOPMENT AND EVALUATION OF THE FOUR-MARKER EC CLASSIFIER

#### Rationale for a common EC classifier

Three of the six primary intestinal studies grouped enterochromaffin (EC) cells with other enteroendocrine cells (Burclaff et al., 2022; Wang et al., 2020; Yu et al., 2021a). To compare cells across studies, we fitted a classifier without using EC-specific labels. We chose four markers (Table S3). *TPH1* and *SLC18A1* encode proteins involved in serotonin synthesis and vesicular loading, respectively. *FEV* and *LMX1A* encode transcription factors expressed in intestinal EC cells (Elmentaite et al., 2021; Gross et al., 2016).

#### Classifier design and fitting

We fitted the classifier to 1,164 enteroendocrine cells from four intestinal studies (Burclaff et al., 2022; Elmentaite et al., 2020; Wang et al., 2020; Yu et al., 2021a; Figure S1A). For each cell, we averaged the standardized ln(1 + CPM) expression of the four genes. A two-component Gaussian mixture fitted to these scores gave a cutoff of 0.482. Cells with scores at or above the cutoff and at least two detected markers were candidates for EC classification.

For each candidate, we tested whether more of its 25 nearest neighbors were also candidates than expected by chance. Of the 1,164 fitting cells, 265 met all three criteria, including support from neighboring cells (adjusted p ≤ 0.05). Outside classifier development and evaluation, we used published labels to identify intestinal EC cells.

#### Agreement with published EC labels

We applied the fitted classifier without modification to four held-out datasets with published EC labels. The Elmentaite 2020 fitting and Elmentaite 2021 test datasets had no donors in common. Among cells labeled as EC, the proportion that met all three criteria was 71% in Hickey 2023, 56% in Elmentaite 2021, 14% in Egozi 2021 and 99% in McCauley 2023 human intestinal organoid (HIO) grafts (Figure S1B).

In each dataset, at most 5.3% of the other terminal enteroendocrine cells met all three criteria when we pooled subtypes. In Hickey 2023, secretin-producing S cells accounted for 40 of the 61 such calls. Of the 100 S cells in that study, 40 met all three criteria.

In Egozi 2021, 32% of EC-labeled cells had at least three markers detected, compared with 70-99% in the other three test datasets. In Elmentaite 2021, agreement was similar in fetal and adult EC-labeled cells (56% and 58%, respectively). Among the nine Hickey 2023 donors, agreement ranged from 14% to 90%. The donor with the lowest agreement (14%) also had the lowest sequencing depth, with a median of 729 counts per EC-labeled nucleus, compared with 2,177-6,981 in the other eight donors (48-90% agreement).

#### Clustering without the four markers

We excluded the four classifier genes from the embedding and clustering of the fitting cells. Of the 265 cells classified as EC, 180 fell in two clusters annotated as EC (Figure S1C,D). These cells shared expression patterns beyond the four markers. Reference cell identities guided our choice of clustering resolution, and the EC reference gene set included all four markers. The clustering therefore did not provide an independent validation of the classifier.

#### Application to SC-islet populations

Across the six SC-islet studies, 67.9-97.9% of SC-SICs and 4.7-12.2% of SC-β cells scored above the cutoff (Figure 1E). With all three criteria, the classifier identified 66-98% of SC-SICs and 1-8% of other SC endocrine cells, including SC-β cells, as EC cells (Figure S1E). Most SC-SICs met the marker criteria we established in intestinal cells. In the main text, we examine how closely SC-SICs resemble intestinal EC cells beyond these four markers.

### REFERENCES

Augsornworawat, P., Maxwell, K.G., Velazco-Cruz, L., and Millman, J.R. (2020). Single-Cell Transcriptome Profiling Reveals β Cell Maturation in Stem Cell-Derived Islets after Transplantation. Cell Rep. *32*, 108067. 10.1016/j.celrep.2020.108067.

Augsornworawat, P., Hogrebe, N.J., Ishahak, M., Schmidt, M.D., Marquez, E., Maestas, M.M., Veronese-Paniagua, D.A., Gale, S.E., Miller, J.R., Velazco-Cruz, L., et al. (2023). Single-nucleus multi-omics of human stem cell-derived islets identifies deficiencies in lineage specification. Nat. Cell Biol. *25*, 904–916. 10.1038/s41556-023-01150-8.

Balboa, D., Barsby, T., Lithovius, V., Saarimäki-Vire, J., Omar-Hmeadi, M., Dyachok, O., Montaser, H., Lund, P.E., Yang, M., Ibrahim, H., et al. (2022). Functional, metabolic and transcriptional maturation of human pancreatic islets derived from stem cells. Nat. Biotechnol. *40*, 1042–1055. 10.1038/s41587-022-01219-z.

Bandesh, K., Motakis, E., Nargund, S., Kursawe, R., Selvam, V., Ansarullah, Bhuiyan, R.M., Eryilmaz, G.N., Willett, A.M., White, J.K., et al. (2026). Deep single-cell decoding of human pancreatic islets reveals T2D β-cell gene expression defects. EMBO Journal *45*, 3978–4005. 10.1038/s44318-026-00744-w.

Burclaff, J., Bliton, R.J., Breau, K.A., Ok, M.T., Gomez-Martinez, I., Ranek, J.S., Bhatt, A.P., Purvis, J.E., Woosley, J.T., and Magness, S.T. (2022). A Proximal-to-Distal Survey of Healthy Adult Human Small Intestine and Colon Epithelium by Single-Cell Transcriptomics. CMGH *13*, 1554–1589. 10.1016/j.jcmgh.2022.02.007.

Du, Y., Liang, Z., Wang, S., Sun, D., Wang, X., Liew, S.Y., Lu, S., Wu, S., Jiang, Y., Wang, Y., et al. (2022). Human pluripotent stem-cell-derived islets ameliorate diabetes in non-human primates. Nat. Med. *28*, 272–282. 10.1038/s41591-021-01645-7.

Egozi, A., Llivichuzhca-Loja, D., McCourt, B.T., Bahar Halpern, K., Farack, L., An, X., Wang, F., Chen, K., Konnikova, L., and Itzkovitz, S. (2021). Insulin is expressed by enteroendocrine cells during human fetal development. Nat. Med. *27*, 2104–2107. 10.1038/s41591-021-01586-1.

Elmentaite, R., Ross, A.D.B., Roberts, K., James, K.R., Ortmann, D., Gomes, T., Nayak, K., Tuck, L., Pritchard, S., Bayraktar, O.A., et al. (2020). Single-Cell Sequencing of Developing Human Gut Reveals Transcriptional Links to Childhood Crohn’s Disease. Dev. Cell *55*, 771-783.e5. 10.1016/j.devcel.2020.11.010.

Elmentaite, R., Kumasaka, N., Roberts, K., Fleming, A., Dann, E., King, H.W., Kleshchevnikov, V., Dabrowska, M., Pritchard, S., Bolt, L., et al. (2021). Cells of the human intestinal tract mapped across space and time. Nature *597*, 250–255. 10.1038/s41586-021-03852-1.

Fasolino, M., Schwartz, G.W., Patil, A.R., Mongia, A., Golson, M.L., Wang, Y.J., Morgan, A., Liu, C., Schug, J., Liu, J., et al. (2022). Single-cell multi-omics analysis of human pancreatic islets reveals novel cellular states in type 1 diabetes. Nat. Metab. *4*, 284–299. 10.1038/s42255-022-00531-x.

Gross, S., Garofalo, D.C., Balderes, D.A., Mastracci, T.L., Dias, J.M., Perlmann, T., Ericson, J., and Sussel, L. (2016). The novel enterochromaffin marker Lmx1a regulates serotonin biosynthesis in enteroendocrine cell lineages downstream of Nkx2.2. Development (Cambridge) *143*, 2616–2628. 10.1242/dev.130682.

Hickey, J.W., Becker, W.R., Nevins, S.A., Horning, A., Perez, A.E., Zhu, C., Zhu, B., Wei, B., Chiu, R., Chen, D.C., et al. (2023). Organization of the human intestine at single-cell resolution. Nature *619*, 572–584. 10.1038/s41586-023-05915-x.

Maxwell, K.G., Augsornworawat, P., Velazco-Cruz, L., Kim, M.H., Asada, R., Hogrebe, N.J., Morikawa, S., Urano, F., and Millman, J.R. (2020). Gene-edited human stem cell–derived β cells from a patient with monogenic diabetes reverse preexisting diabetes in mice. Sci. Transl. Med. *12*, eaax9106. 10.1126/scitranslmed.aax9106.

McCauley, H.A., Riedman, A.M., Enriquez, J.R., Zhang, X., Watanabe-Chailland, M., Sanchez, J.G., Kechele, D.O., Paul, E.F., Riley, K., Burger, C., et al. (2023). Enteroendocrine Cells Protect the Stem Cell Niche by Regulating Crypt Metabolism in Response to Nutrients. CMGH *15*, 1293–1310. 10.1016/j.jcmgh.2022.12.016.

Olaniru, O.E., Kadolsky, U., Kannambath, S., Vaikkinen, H., Fung, K., Dhami, P., and Persaud, S.J. (2023). Single-cell transcriptomic and spatial landscapes of the developing human pancreas. Cell Metab. *35*, 184-199.e5. 10.1016/j.cmet.2022.11.009.

Siehler, J., Bilekova, S., Chapouton, P., Dema, A., Albanese, P., Tamara, S., Jain, C., Sterr, M., Enos, S.J., Chen, C., et al. (2024). Inceptor binds to and directs insulin towards lysosomal degradation in β cells. Nat. Metab. *6*, 2374–2390. 10.1038/s42255-024-01164-y.

Siletti, K., Hodge, R., Mossi Albiach, A., Lee, K.W., Ding, S.L., Hu, L., Lönnerberg, P., Bakken, T., Casper, T., Clark, M., et al. (2023). Transcriptomic diversity of cell types across the adult human brain. Science *382*, eadd7046. 10.1126/SCIENCE.ADD7046.

Veres, A., Faust, A.L., Bushnell, H.L., Engquist, E.N., Kenty, J.H.R., Harb, G., Poh, Y.C., Sintov, E., Gürtler, M., Pagliuca, F.W., et al. (2019). Charting cellular identity during human in vitro β-cell differentiation. Nature *569*, 368–373. 10.1038/s41586-019-1168-5.

Wang, Y., Song, W., Wang, J., Wang, T., Xiong, X., Qi, Z., Fu, W., Yang, X., and Chen, Y.-G. (2020). Single-cell transcriptome analysis reveals differential nutrient absorption functions in human intestine. Journal of Experimental Medicine *217*, e20191130. 10.1084/jem.20191130.

Yu, Q., Kilik, U., Holloway, E.M., Tsai, Y.H., Harmel, C., Wu, A., Wu, J.H., Czerwinski, M., Childs, C.J., He, Z., et al. (2021a). Charting human development using a multi-endodermal organ atlas and organoid models. Cell *184*, 3281-3298.e22. 10.1016/j.cell.2021.04.028.

Yu, X.-X., Qiu, W.-L., Yang, L., Wang, Y.-C., He, M.-Y., Wang, D., Zhang, Y., Li, L.-C., Zhang, J., Wang, Y., et al. (2021b). Sequential progenitor states mark the generation of pancreatic endocrine lineages in mice and humans. Cell Res. *31*, 886–903. 10.1038/s41422-021-00486-w.

Zhu, H., Wang, G., Nguyen-Ngoc, K.V., Kim, D., Miller, M., Goss, G., Kovsky, J., Harrington, A.R., Saunders, D.C., Hopkirk, A.L., et al. (2023). Understanding cell fate acquisition in stem-cell-derived pancreatic islets using single-cell multiome-inferred regulomes. Dev. Cell *58*, 727-743.e11. 10.1016/j.devcel.2023.03.011.
